# Distinct roles of SARD1 paralogs and CBP60g in tobacco immunity

**DOI:** 10.64898/2026.12.21.775006

**Authors:** Houssam E. S. Bensedira, Hisashi Nishiwaki, Okon O. Unung, Yui Fujita, Hikaru Goda, Hidetaka Kaya, Takashi Yaeno, Kappei Kobayashi

**Author notes:** Author for correspondence: Kappei Kobayashi.

## Abstract

• The transcription factors CBP60g and SARD1 function redundantly to promote salicylic acid (SA)-mediated resistance to bacterial pathogens by regulating the isochorismate pathway of SA biosynthesis in *Arabidopsis thaliana*. However, their contributions to immunity in other plant species, particularly against viral pathogens, remain poorly understood.

• Their functions in antiviral immunity were studied in *Nicotiana tabacum* carrying the tomato mosaic virus (ToMV) resistance gene *N’* using knockdown and overexpression lines in combination with transcriptome analysis.

• *NtSARD1* paralogs played an essential role in antiviral resistance: knockdown of *NtSARD1* paralogs compromised ToMV resistance despite sustained SA accumulation, whereas their overexpression enhanced virus resistance. In contrast, knockdown of *NtCBP60g* alleviated virus infection-associated growth suppression without affecting antiviral resistance, suggesting its role in the growth-defense trade-off. Transcriptome analysis identified defense-related transcription factor genes and phytohormone signaling-associated genes potentially underlying the distinct phenotypes of *NtSARD1* and *NtCBP60g* knockdown plants. Unlike in antiviral defense, *NtSARD1* paralogs and *NtCBP60g* played partially redundant roles in antibacterial defense, as reported in *Arabidopsis*.

• Together, these findings highlight the functional specialization of CBP60 family immune regulators in plant immunity and pathogenesis.

## Introduction

Plants deploy a multilayered immune system to detect and restrict pathogen invasion (Jones & Dangl, 2006). Cell surface pattern-recognition receptors (PRRs) detect conserved microbe-associated molecular patterns (MAMPs) and activate pattern-triggered immunity (PTI) (Ngou *et al*., 2021; Yuan *et al*., 2021). Adapted pathogens deliver effectors that suppress or manipulate PTI (Ngou *et al*., 2022). To combat such pathogens, plants have evolved intracellular receptors with nucleotide-binding and leucine-rich repeat domains (NLRs) that perceive specific effectors and activate effector-triggered immunity (ETI) (Tsuda *et al*., 2009). ETI generally induces a rapid and robust defense response, often associated with a localized hypersensitive response (HR), which can help restrict pathogen multiplication and spread (Balint-Kurti, 2019). Unlike most bacterial and fungal pathogens, viruses replicate intracellularly, and therefore, antiviral defense depends strongly on RNA silencing and NLRs, although virus-derived double-stranded RNAs (dsRNAs) can also activate PTI responses (Niehl *et al*., 2016). In RNA silencing or RNA interference (RNAi), dsRNAs are processed by Dicer-like (DCL) proteins into virus-derived small interfering RNAs (vsiRNAs), which guide Argonaute (AGO)-containing complexes to complementary viral RNAs for degradation (Harvey *et al*., 2011). Host RNA-dependent RNA polymerases (RDRs) can amplify this response by generating secondary vsiRNAs. In turn, many viruses produce viral suppressors of RNA silencing that interfere with different components of the pathway (Lakatos *et al*., 2006). Effective antiviral resistance therefore depends on the coordinated action of RNAi, NLR-mediated immunity, and defense-hormone signaling (Incarbone *et al*., 2023).

Salicylic acid (SA) is a central phytohormone that coordinates local and systemic immune responses (Yalpani *et al*., 1991; Park *et al*., 2007). It contributes to antiviral immunity by restricting viral replication and movement and interacting with antiviral RNA-silencing pathways (Incarbone *et al*., 2023). SA-responsive transcription is mediated largely through NONEXPRESSOR OF PATHOGENESIS-RELATED GENES 1 (NPR1), a transcriptional coactivator that promotes the expression of defense-related genes, including *PR1* (Kumar *et al*., 2022; Peng *et al*., 2026). SA and NPR1 are also essential for the establishment of systemic acquired resistance (SAR), a long-lasting state of enhanced resistance in uninfected tissues following localized pathogen infection (Wu *et al*., 2012; Yildiz *et al*., 2021). SA is synthesized mainly through the isochorismate synthase (ICS) pathway in *Arabidopsis thaliana* (Rekhter *et al*., 2019), while in several other plant species, via the phenylalanine ammonia-lyase (PAL) pathway (Lefevere *et al*., 2020; Hong *et al*., 2025; Liu *et al*., 2025), including tobacco during tobacco mosaic virus (TMV) infection (Ogawa *et al*., 2006). Because the ICS and PAL pathways are controlled by partly distinct regulatory networks (Rekhter *et al*., 2019; Takagi *et al*., 2022; Liu *et al*., 2025; Ma *et al*., 2025), mechanisms of SA biosynthesis and its regulation established in *Arabidopsis* cannot be extrapolated directly to tobacco.

CALMODULIN-BINDING PROTEIN 60g (CBP60g) and SYSTEMIC ACQUIRED RESISTANCE DEFICIENT 1 (SARD1) belong to the plant-specific CBP60 family of transcription factors (TFs) and have partially redundant roles in *Arabidopsis* immunity (Wang *et al*., 2011; Zheng *et al*., 2022). Both TFs bind many gene promoters involved in plant immunity, including *WRKY70*, *LURP1,* SA-producing *ICS1*, and N-hydroxypipecolic acid-producing *ALD1* and *FMO1* required for SAR (Sun *et al*., 2015; Zhou *et al*., 2018; Liu *et al*., 2026). Their regulatory network is therefore involved in PTI, ETI, and SAR. Consistent with this broad regulatory activity, the *Arabidopsis sard1 cbp60g* double mutant exhibits strongly reduced pathogen-induced SA accumulation and defense-gene expression, impaired SAR, and increased bacterial growth (Wang *et al*., 2009, 2011; Zhang *et al*., 2010). Nevertheless, *CBP60g* and *SARD1* are not completely interchangeable (Sun *et al*., 2015).

Beyond *Arabidopsis*, evidence from diverse crop species supports a conserved connection between CBP60-type TFs and plant immunity, while also pointing to distinct regulatory contexts. For instance, in tomato, CBP60 family TFs are induced by pathogen infection (Shivnauth *et al*., 2023), as they are in rice (Kumari *et al*., 2022). In *Nicotiana* species, CBP60g and SARD1 regulate expression of *HSR201* and *HSR203J*, which encode benzyl alcohol O-benzoyltransferase (BEBT) and benzyl salicylate esterase (BSE), respectively (Takagi *et al*., 2022). These enzymes act within the PAL pathway of SA biosynthesis (Liu *et al*., 2025; Ma *et al*., 2025). Furthermore, disruption of *NtSARD1* in allotetraploid *N. tabacum* reduces SA accumulation and antibacterial resistance, demonstrating that *SARD1* function in immunity is conserved in tobacco (Dai *et al*., 2024). However, it remains unclear whether *NtCBP60g* and *NtSARD1* contribute equivalently to defense in tobacco.

The central position of *CBP60g* and *SARD1* in immunity also makes them potential targets of pathogen virulence factors. For example, the *Verticillium dahliae* effector VdSCP41 targets *CBP60g*, thereby interfering with its transcriptional activity (Qin *et al*., 2018). Consistent with the possibility that such interactions impose selective pressure, *CBP60g* and *SARD1* have undergone rapid, lineage-specific evolution, reflecting variation in pathogen-effector pressure among plant lineages (Zheng *et al*., 2022). This diversification raises the possibility that their contributions to immunity differ among plant species and pathosystems. However, current knowledge of their function is largely from *Arabidopsis*, where *SARD1* and *CBP60g* redundantly regulate antibacterial immunity and SA-associated defense (Wang *et al*., 2011; Perrar *et al*., 2026). Whether their diversification has resulted in distinct or pathogen-specific functions, particularly in antiviral immunity, remains poorly understood.

*Nicotiana tabacum* is a well-established experimental system for studying antiviral immunity, particularly NLR-mediated resistance to members of the genus *Tobamovirus* (Whitham *et al*., 1994; Sekine *et al*., 2012). The *N* and *N′* resistance genes confer antiviral resistance accompanied by an HR to distinct spectra of tobamoviruses (Sekine *et al*., 2012). The *N* gene provides relatively broad resistance to tobamoviruses, including tobacco mosaic virus (TMV), whereas *N′* can confer resistance to tomato mosaic virus (ToMV), but not TMV. Previously, we reported SK3 tobacco, a derivative of *N. tabacum* cv. Petit Havana SR1 carrying a functional *N′* gene (Miyoshi *et al*., 2024). Using the SK3-ToMV pathosystem and a hairpin RNA-mediated gene silencing approach, we investigated the roles of *NtCBP60g* and the two *NtSARD1* paralogs, *NtSARD1A* and *NtSARD1B* (Unung *et al*., 2024), in *N′*-mediated resistance to ToMV.

Here we report that *NtSARD1* paralogs and *NtCBP60g* play distinct roles in tobacco immunity. The knockdown (KD) of *NtSARD1* paralogs compromised *N′*-mediated resistance to ToMV without reducing SA accumulation. Consistently, their overexpression (OE) enhanced resistance, identifying them as major positive regulators of antiviral resistance. In contrast, KD of *NtCBP60g* alleviated the growth suppression associated with ToMV infection while maintaining antiviral resistance, suggesting its role in the growth-defense tradeoff. These findings provide new insights into the functional differentiation of plant immunity regulatory genes and highlight their potential for improving disease resistance with minimal growth penalties.

## Materials and methods

### Identification of *Nicotiana tabacum* homologs of CBP60g and SARD1

Protein sequences of SARD1 and CBP60g homologs from allotetraploid *Nicotiana tabacum* (Zan *et al*., 2025) were obtained via BLAST searches on the Sol Genomics Network (https://solgenomics.net/organism/Nicotiana_tabacum/genome). The amino acid sequences of *Arabidopsis* AtSARD1 (At1g73805) and AtCBP60g (At5g26920) were used as queries against both the Edwards and Sierro *N. tabacum* genome datasets (Sierro *et al*., 2014; Edwards *et al*., 2017). The search found that *N. tabacum* carries two *NtSARD1* paralogs, *NtSARD1A* and *NtSARD1B*, each represented by S- and T-subgenome copies (Unung *et al*., 2024). Phylogenetic analysis was performed using the amino acid sequences identified in the *N. tabacum* TN90 dataset (Sierro et al., 2014), together with tobacco homologs and reference sequences from other plant species described by Zheng et al. (2022). Amino acid sequences were aligned using MUSCLE in Molecular Evolutionary Genetics Analysis version 11 (MEGA11) software (Tamura *et al*., 2021). Phylogenetic trees were constructed using the maximum-likelihood method with 1000 bootstrap replicates.

### Plant materials and growth conditions

SK3 plants were used as the control for virus-resistance assays and as the genetic background for the KD lines. The SK3 line was generated from *N. tabacum* cv. Petit Havana SR1 by CRISPR/Cas9-mediated editing to restore the functional *N′* resistance gene, which confers resistance to ToMV (Miyoshi *et al*., 2024). SK3 and its derivatives (see below) were grown in a 1:1 mixture of vermiculite and commercial soil mix (Super Mix; Sakata Seeds, Yokohama, Japan) at 25 °C under a 16 h light/8 h dark photoperiod. Plants were fertilized once a week with 1000-fold diluted liquid fertilizer (Hyponex Gen-eki; Hyponex Japan, Osaka, Japan).

### Design of hairpin RNA constructs

The selected sequences of *NtSARD1AS*, *NtSARD1AT*, *NtSARD1BS*, *NtSARD1BT*, *NtCBP60gS*, and *NtCBP60gT* (Table S1) were aligned with other *N. tabacum* CBP60 family genes. Approximately 200-bp coding sequence fragments specific to each target gene and showing low similarity to other CBP60 family members were selected for silencing. To generate hairpin RNA constructs, the selected *NtSARD1* fragments and *NtCBP60g* fragments were placed upstream of a *GUS* spacer sequence in reverse orientation and downstream of the spacer in forward orientation. The target fragments were amplified using GXL DNA polymerase (Takara Bio, Kusatsu, Japan) and primers shown in Table S2, and assembled by Golden Gate assembly using the type IIS restriction enzyme BsaI (Engler *et al*., 2008). The assembled fragments were then cloned into the XbaI and SacI sites of the pRI-PcUBI-OsADH-SpCas9-Hyg vector (Kaya *et al*., 2016), replacing the OsADH-SpCas9 region, using the HiFi DNA Assembly Kit (New England Biolabs, Tokyo, Japan). Recombinant plasmids were confirmed by sequencing and introduced into *Agrobacterium tumefaciens* strain LBA4404 for transformation of SK3 tobacco plants.

### Design of overexpression (OE) constructs

To generate estradiol-inducible overexpression constructs for *NtSARD1A*, *NtSARD1B*, and *NtCBP60g*, the pER8 expression vector (Zuo *et al*., 2000) was modified to include a hemagglutinin (HA) epitope tag. An HA-tag DNA fragment was generated by PCR using the ER8p-L-H-F and L-H-ER8pA-R primers and inserted into the XhoI/SpeI-digested pER8 vector using HiFi DNA Assembly, generating the modified pER8ChIPHA vector. The coding sequences of *NtSARD1A*, *NtSARD1B*, and *NtCBP60g* were amplified individually from tobacco cDNA using PrimeSTAR GXL DNA Polymerase (Takara Bio, Japan). The amplified fragments were purified and inserted individually into the XhoI-linearized pER8ChIPHA vector using NEBuilder HiFi DNA Assembly. Recombinant plasmids were screened by colony PCR using the GVGproF3 and GVGterR2 primers. The *NtSARD1A* and *NtSARD1B* constructs were further verified by DNA sequencing. The resulting plasmids were introduced into *Agrobacterium tumefaciens* strain LBA4404 for tobacco transformation.

### Plant transformation

KD lines targeting the *NtSARD1* paralogs (S1AB), *NtCBP60g* (60g), and both (60gS1AB) were generated as follows. Transformation of aseptically grown SK3 plants was performed as described (Horsch *et al*., 1985). The presence of the transgene was initially confirmed in T_0_ plants by PCR amplification of the *GUS* spacer region. *GUS* PCR-positive T_0_ plants were selected and used to produce T_1_ seeds. T_1_ seedlings were selected on vitamin- and hormone-free MS medium containing 30 mg L⁻¹ hygromycin. Seedlings were grown until the two-leaf stage, transplanted to soil, and grown to obtain seeds. T_2_ progenies were subsequently screened on the same medium until homozygous lines were identified. Homozygous T_2_ 60g line 4 and S1AB line 12 plants were used for phenotypic and molecular analyses. The 60gS1AB line was generated by crossing homozygous T_2_ 60g line 4 with S1AB line 12 plants.

Estradiol-inducible OE lines of *NtCBP60g* (60g-OE), *NtSARD1A* (1A-OE), and *NtSARD1B* (1B-OE) were also generated in the SK3 genetic background using *A. tumefaciens* strain LBA4404 carrying the corresponding OE constructs. Plant transformation and selection for homozygous lines were performed using the same procedure described for KD lines.

### RNA extraction and reverse transcription quantitative PCR (RT-qPCR)

Total RNA was isolated from leaf samples using the ISOSPIN Plant RNA Kit (Nippon Gene, Tokyo, Japan) with on-column DNase I digestion to remove genomic DNA. Complementary DNA (cDNA) was synthesized from 2 µg of total RNA using ReverTra Ace™ (TOYOBO, Osaka, Japan). The resulting cDNA was diluted 25-fold before qPCR on a QuantStudio Real-Time PCR system (Thermo Fisher, Waltham, MA, USA) using the KAPA SYBR FAST qPCR Kit (Roche Sequencing Solutions, Indianapolis, IN, USA). The primers used for qPCR are listed in Table S3. The qPCR cycling conditions were as follows: initial denaturation at 95 °C for 30 s, followed by 40 cycles of 95 °C for 10 s and 60 °C for 20 s, and a final melting curve analysis at 95 °C for 15 s, 60 °C for 1 min, and 95 °C for 15 s. Unless otherwise indicated, three biological replicates, each with at least two technical replicates, were analyzed. The relative expression levels of target genes were calculated using the 2^−ΔΔCt^ method, with *NtEF1α* as the internal reference gene.

### Virus inoculation and evaluation

The fourth leaves of five-leaf-stage, soil-grown plants were dusted with carborundum and mechanically inoculated with partially purified ToMV diluted in 10 mM HEPES-NaOH buffer, pH 7.2. Mock inoculation used the same buffer. Virus concentrations are indicated in the figure legends. At the indicated days post-inoculation (dpi), inoculated leaves and uninoculated upper leaves were harvested and scanned. Virus spread was evaluated by tissue blot immunoassay as described (Kobayashi & Hohn, 2004). Briefly, leaf sap was printed onto filter paper using a hammer. ToMV was detected using an anti-ToMV coat protein antibody (Japan Plant Protection Association, Tokyo, Japan) and a goat anti-rabbit IgG antibody–alkaline phosphatase conjugate (Bio-Rad, Hercules, CA, USA). For pepper mild mottle virus (PMMoV) inoculation, leaves were infiltrated with *Agrobacterium tumefaciens* carrying the pBTPIW vector (Tomita *et al*., 2011). PMMoV spread was evaluated as described above, and PMMoV was detected using an anti-PMMoV coat protein antibody (generous gift from Dr. Koki Fujisaki). Necrotic lesion areas and virus-positive areas on tissue blots were quantified using ImageJ software (Bensedira & Chehaba, 2026). ToMV RNA was detected by RT-PCR in upper uninoculated leaves and by RT-qPCR in inoculated leaves using ToMV primers listed in Table S3.

### Flg22 treatment

The flg22 was synthesized based on the *Pseudomonas syringae* pv. *tabaci* 6605 flg22 sequence reported by Naito *et al*. (2008). The fourth leaves of five-leaf-stage SK3 plants were infiltrated with flg22 or a scrambled flg22-derived peptide (Scr), which was used as a negative control. The peptides were diluted in autoclaved ultrapure water to a final concentration of 100 nM and infiltrated into leaves. Samples were collected from infiltrated leaves at 1, 3, and 8 h post-infiltration. *NtWRKY29*, a PTI marker gene, was used as a positive control for flg22-induced gene expression.

### Salicylic acid (SA), methyl jasmonate (MeJA), and estradiol (Est) treatments

The fourth leaves of five-leaf-stage, soil-grown plants were used for SA, MeJA, and Est treatments. SA and MeJA were dissolved in absolute ethanol, while Est was dissolved in DMSO to prepare stock solutions. For spray treatments, SA (1 mM), MeJA (500 µM), and Est (10 µM) were diluted in tap water containing 0.01% Tween 20 and applied to leaves by spraying. For infiltration treatments, SA (500 µM) and Est (50 µM) were diluted in 10 mM MES buffer (pH 5.7) and infiltrated into leaves using a needleless syringe. For all treatments, the corresponding mock controls contained the same final concentrations of ethanol or DMSO as their respective treatment solutions, along with the same buffer components. For SA-induced resistance and Est-inducible overexpression assays, ToMV was mechanically inoculated onto treated leaves 24 h after the respective treatments.

### Bacterial infection and growth quantification

*Pseudomonas syringae* pv. *tomato* MAFF301591 (Pst) and *Pseudomonas syringae* pv. *glycinea* MAFF301683 (Psg) were grown on PY agar medium (per liter: 20 g Bacto peptone, 10 g yeast extract, and 15 g agar) at 28 °C for 24 h in the dark. A single colony was transferred to 3 mL PY liquid medium and cultured overnight at 28 °C with shaking. The fourth leaves of five-leaf-stage, soil-grown SK3 and KD plants were infiltrated using a needleless syringe with 10 mM MgSO₄ (mock infection) or bacterial suspensions of indicated OD₆₀₀. Bacterial growth was quantified using a DNA-based real-time PCR assay as previously described (Ross & Somssich, 2016) at 4 dpi. Leaf discs were collected and homogenized in liquid nitrogen using a bead beater. Genomic DNA was extracted using the ISOSPIN Plant DNA Kit (Nippon Gene, Tokyo, Japan). The *oprF* and *Nia-1* primer pairs (Table S3) were used to specifically amplify *Pseudomonas* genomic DNA and the single-copy tobacco gene *Nia-1* (Korchinski *et al*., 2016) as an internal reference, respectively. Relative bacterial abundance was calculated based on ΔCt values between *oprF* and *Nia-1*. For colony-forming unit (CFU) assays, three leaf discs (6 mm in diameter) were collected at the indicated time points after infiltration and homogenized in 500 µL of 10 mM MgSO₄. After serial dilution, 10 µL aliquots of each dilution were plated onto PY agar and incubated at 28 °C for 24 h. Thereafter bacterial colonies were counted and were expressed as log₁₀ CFU cm⁻² of leaf tissue.

### Phytohormone extraction and quantification

Phytohormones were extracted as described by Shields *et al*. (2025), with modifications. Fresh leaf tissue (about 300 mg) was collected from plants 3 days after mock or ToMV inoculation (10 µg mL⁻¹), or 8 h after Pst infiltration (OD₆₀₀ = 0.02). Samples were immediately frozen in liquid nitrogen and bead-homogenized. Metabolites were extracted by adding 1000 µL of absolute methanol containing 0.1 g L⁻¹ butylated hydroxytoluene (BHT) as an antioxidant and 100 µM *o*-anisic acid (OAA) as an internal standard. Samples were vortexed and incubated at 4 °C overnight. After centrifugation, the supernatant was transferred to a new tube. The extracts were dried using a SpeedVac concentrator and resuspended in 200 µL of 30% methanol. SA and salicylic acid glucoside (SAG) were quantified using a liquid chromatography–quadrupole time-of-flight mass spectrometry system (LC–Q-TOF MS; Xevo, Waters, Milford, MA, USA) operated in negative electrospray ionization (ESI) mode. Chromatographic separation was carried out on an Acquity UPLC BEH C18 column (1.7 µm, 2.1 × 100 mm) using water and methanol as mobile phases in gradient mode at a flow rate of 0.2 mL min⁻¹. The MS analytical conditions were as follows: capillary voltage, 2.5 kV; sampling cone voltage, 30 V; extraction cone voltage, 2.0 V; source temperature, 120 °C; desolvation temperature, 450 °C; cone gas flow, 50 L h⁻¹; desolvation gas flow, 1000 L h⁻¹; and collision energy, 15–30 eV. Target metabolite levels for SA (C₇H₆O₃, [M–H]⁻, *m/z* 137.02) and SAG (C₁₃H₁₆O₈, [M–H]⁻, *m/z* 299.08) were determined by integrating peak areas. Metabolites were quantified using calibration curves and OAA-normalized peak areas, correcting for the fivefold difference in nominal OAA concentrations between extracts (500 µM) and standards (100 µM), and expressed per gram of fresh weight (FW). SA and SAG were not detected in mock samples, which were plotted at the lowest calibration standards that gave detectable peaks (13.1 and 300 ng mL⁻¹, respectively, normalized to 300 mg FW) and excluded from statistical analysis.

### RNA sequencing and data analysis

For transcriptome analysis, RNA was extracted as above at 3 dpi from mock- and ToMV-inoculated leaves of SK3, 60g, S1AB, and 60gS1AB lines. RNA sequencing was performed through a commercial service by Novogene (Tokyo, Japan): strand-specific libraries prepared using dUTP were sequenced on MGI DNBSEQ-T7 sequencing platforms (MGI Tech, Guangdong, China). Data analysis was performed mostly using Claude Code (Anthropic, San Francisco, USA) with the following open-source software. Quality-filtered reads obtained with fastp 0.20.0 (Chen *et al*., 2018) were aligned to the *Nicotiana tabacum* ZY300 reference genome (Zan *et al*., 2025) using HISAT2 2.2.1 (Kim *et al*., 2019). The sorted BAM files generated with SAMtools 1.21 (Danecek *et al*., 2021) were subjected to transcriptome reconstruction and quantification by StringTie 2.2.3 (Pertea *et al*., 2015). After merging the transcriptomes of all 24 samples, expression data were calculated by StringTie and converted by prepDE.py3 for differential expression analysis by DESeq2 1.44.0 (Love *et al*., 2014) in the R 4.2.3 environment. The merged and reconstructed transcriptome was subjected to TransDecoder 5.7.1 (Haas *et al*., 2013) to select coding transcripts. The resulting proteome multifasta was subjected to BLASTp searches using local BLAST 2.17.0+ (NCBI) against the Araport11 proteome (https://www.araport.org/) and four tobacco reference proteomes (Edwards *et al*., 2017; Sierro *et al*., 2024; Wang *et al*., 2024; Zan *et al*., 2025) to prepare a transcript list with multiple annotations. GO enrichment analysis was performed on g:profiler web service (https://biit.cs.ut.ee/gprofiler/gost) with gene-level differential expression analysis data generated with DESeq2. Heatmaps were drawn using R packages pheatmap 1.0.13, RColorBrewer 1.1.3, and ggplot2 4.0.3.

### Statistical analysis

Statistical analyses were performed using GraphPad Prism version 10 (GraphPad Software, Boston, MA, USA). Statistical tests and the numbers of biological replicates are indicated in the corresponding figure legends. Differences were considered statistically significant at *P* < 0.05.

## Results

### *NtSARD1* paralogs and *NtCBP60g* exhibit distinct transcriptional responses to immune stimuli

To investigate potential functional differences between the *NtSARD1* paralogs and *NtCBP60g*, we first examined their transcriptional responses to several immune-inducing stimuli in SK3 plants. In ToMV-inoculated plants, *NtSARD1B* exhibited prominent induction, whereas *NtSARD1A* showed moderate induction, and *NtCBP60g* showed only a marginal increase in transcript levels (Fig. 1A). A similar trend was observed following bacterial challenge. After infiltration with Psg or Pst, *NtSARD1B* showed the highest induction level compared with the other two genes, which exhibited moderate or marginal responses to Psg or Pst, respectively (Fig. 1B, C). SA induced both *NtSARD1* paralogs, but not *NtCBP60g*, significantly at 2 h (Fig. S1A) and 8 h (Fig. 1D) post-treatment (hpt). MeJA significantly downregulated the *NtSARD1* paralogs at 6 hpt, with no significant effect on *NtCBP60g* (Fig. 1E). To determine whether these genes show transcriptional responses during PTI, plants were treated with the bacterial elicitor flg22. The PTI marker gene *NtWRKY29* (Cheng *et al*., 2013) was strongly induced at 1, 3, and 8 hpt compared with the control peptide, confirming PTI activation (Fig. S1B). In the same plants, *NtSARD1A* was significantly induced at 1 hpt but thereafter decreased (Fig. S1C). In contrast, *NtSARD1B* and *NtCBP60g* were not significantly induced (Fig. S1D, E). These expression patterns are summarized in the heatmap (Fig. 1F), highlighting distinct transcriptional responses of the three genes to various immune stimuli.

**Figure 1.**
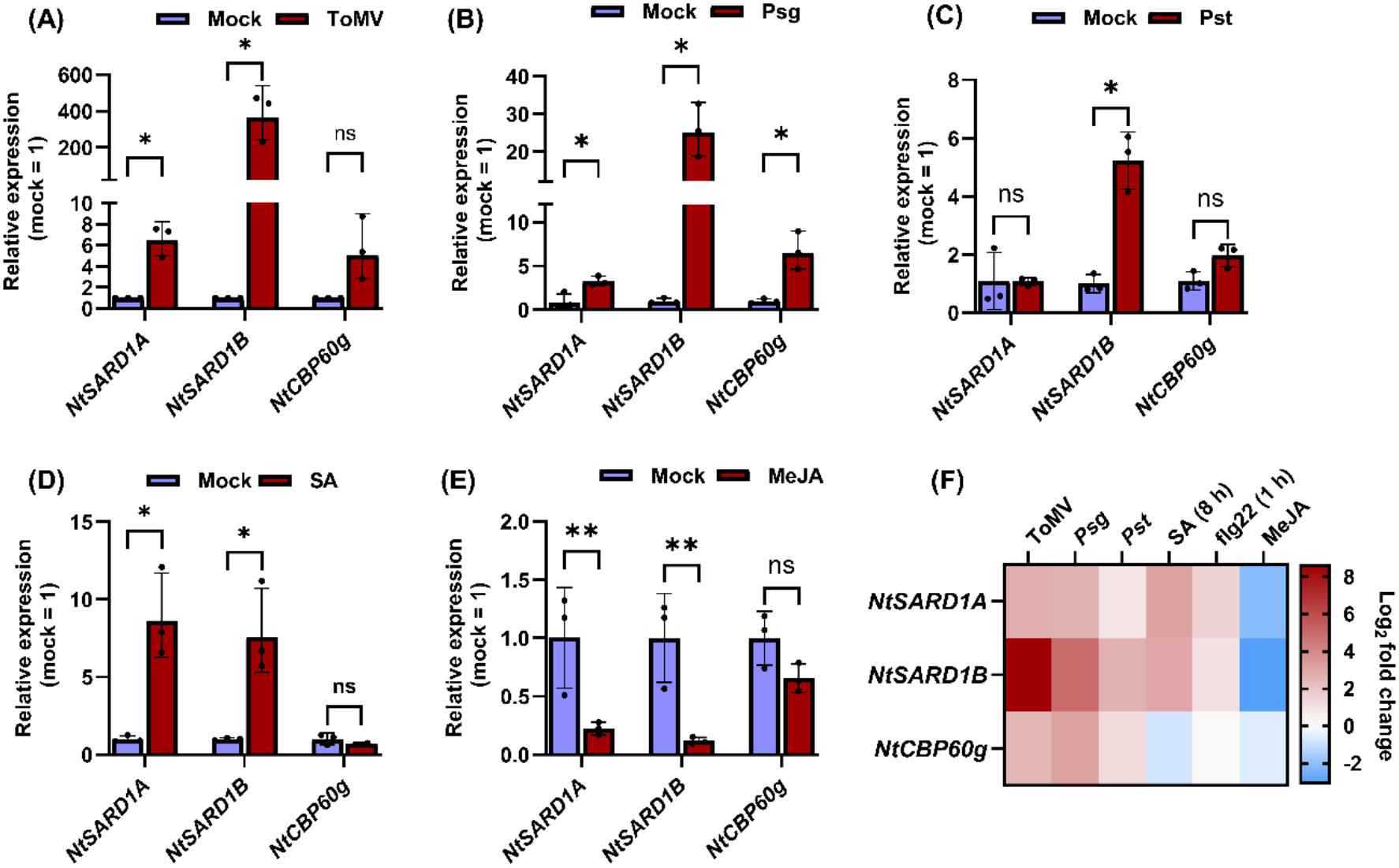
Transcriptional responses of *NtSARD1A*, *NtSARD1B*, and *NtCBP60g* to different stimuli. **(A–E)** Relative expression levels of *NtSARD1A*, *NtSARD1B*, and *NtCBP60g* in the fourth leaves following: **(A)** ToMV mechanical inoculation (5 μg mL⁻¹) at 3 dpi; **(B)** infiltration with *Pseudomonas syringae* pv. *glycinea* (Psg; OD₆₀₀ = 0.001) at 1 dpi; **(C)** infiltration with *Pseudomonas syringae* pv. *tomato* (Pst; OD₆₀₀ = 0.001) at 1 dpi; **(D)** SA infiltration (500 μM) at 8 h post-infiltration; and **(E)** MeJA (500 μM) spray treatment at 6 h. Expression levels were determined by RT-qPCR using *NtEF1α* as an internal reference gene and normalized to the respective mock-treated controls. Values represent means ± standard deviation (SD). Statistical significance was determined using multiple unpaired t-tests; asterisks indicate significant differences compared with mock controls (*, *P* < 0.05; **, *P* < 0.01); ns, not significant. **(F)** Heatmap summarizing the relative expression data shown in (A–E), together with data from flg22-treated fourth leaves at 1 h post-treatment (Fig. S1C–E). Data are presented as log₂ fold change relative to the corresponding mock controls according to the color scale.

### Generation of knockdown lines of *NtSARD1* paralogs and *NtCBP60g*

To investigate the roles of *NtCBP60g*, *NtSARD1A*, and *NtSARD1B* in antiviral resistance, KD lines for these genes were generated in SK3 plants having the *N′* tobamovirus resistance gene. Gene sequences were obtained from public databases (Table S1) and confirmed by phylogenetic analysis of protein products and domain structure comparison (Fig. S2A, B). Hairpin RNA constructs designed to silence either *NtCBP60g* or both *NtSARD1* paralogs (Fig. S3, S4A) were introduced into SK3 and designated as 60g lines or S1AB lines, respectively. Expression analysis of independent T_0_ plants confirmed downregulation of the respective target genes, with 60g lines 3 and 4 and S1AB lines 3 and 12 showing marked downregulation (Fig. S4B, C). Homozygous T_2_ plants from 60g line 4 and S1AB line 12 were selected for subsequent analysis and crossed to generate the combined KD line, 60gS1AB. Expression analysis at 3 dpi of ToMV-inoculated plants confirmed the consistent downregulation of the target TFs transcripts in the corresponding KD lines (Fig. S4D–F).

### Knockdown of *NtSARD1* paralogs, but not *NtCBP60g*, compromises *N′*-mediated local resistance to tobamoviruses without reducing SA accumulation

To examine whether *NtSARD1* paralogs and *NtCBP60g* contribute to *N′*-mediated resistance, SK3, 60g, S1AB, and 60gS1AB plants were inoculated with ToMV, an incompatible pathogen in *N. tabacum* plants carrying the *N′* resistance gene (Saito *et al*., 1989).

At 7 dpi, S1AB and 60gS1AB plants developed larger necrotic lesions than SK3, whereas 60g and SK3 plants exhibited similar lesion phenotypes (Fig. 2A). Quantification of lesion size confirmed that lesions were significantly larger in S1AB and 60gS1AB than in SK3 and 60g, with no clear difference between S1AB and 60gS1AB (Fig. 2B). Consistent with this phenotype, tissue blot immunoassay detecting the ToMV coat protein revealed larger virus-positive areas in S1AB and 60gS1AB compared to SK3 and 60g (Fig. 2C). Analysis in independent 60g and S1AB transgenic lines gave consistent results (Fig. S5A). Quantification of the virus-positive area supported these observations: similarly enhanced viral spread in S1AB and 60gS1AB plants (Fig. 2D). RT-qPCR analysis confirmed a significantly higher ToMV RNA accumulation in S1AB and 60gS1AB than in SK3 and 60g at 3 dpi (Fig. 2E). At 15 dpi, necrosis expanded throughout the inoculated leaves of S1AB and 60gS1AB, but not in SK3 and 60g leaves (Fig. S5B). Systemic spread of ToMV was examined at 23 dpi: not detected in upper uninoculated leaves of any genotype by either RT-PCR or tissue blot immunoassay (Fig. 2H, Fig. S5C), indicating that the *N′*-mediated resistance was not totally abolished in the KD lines.

**Figure 2.**
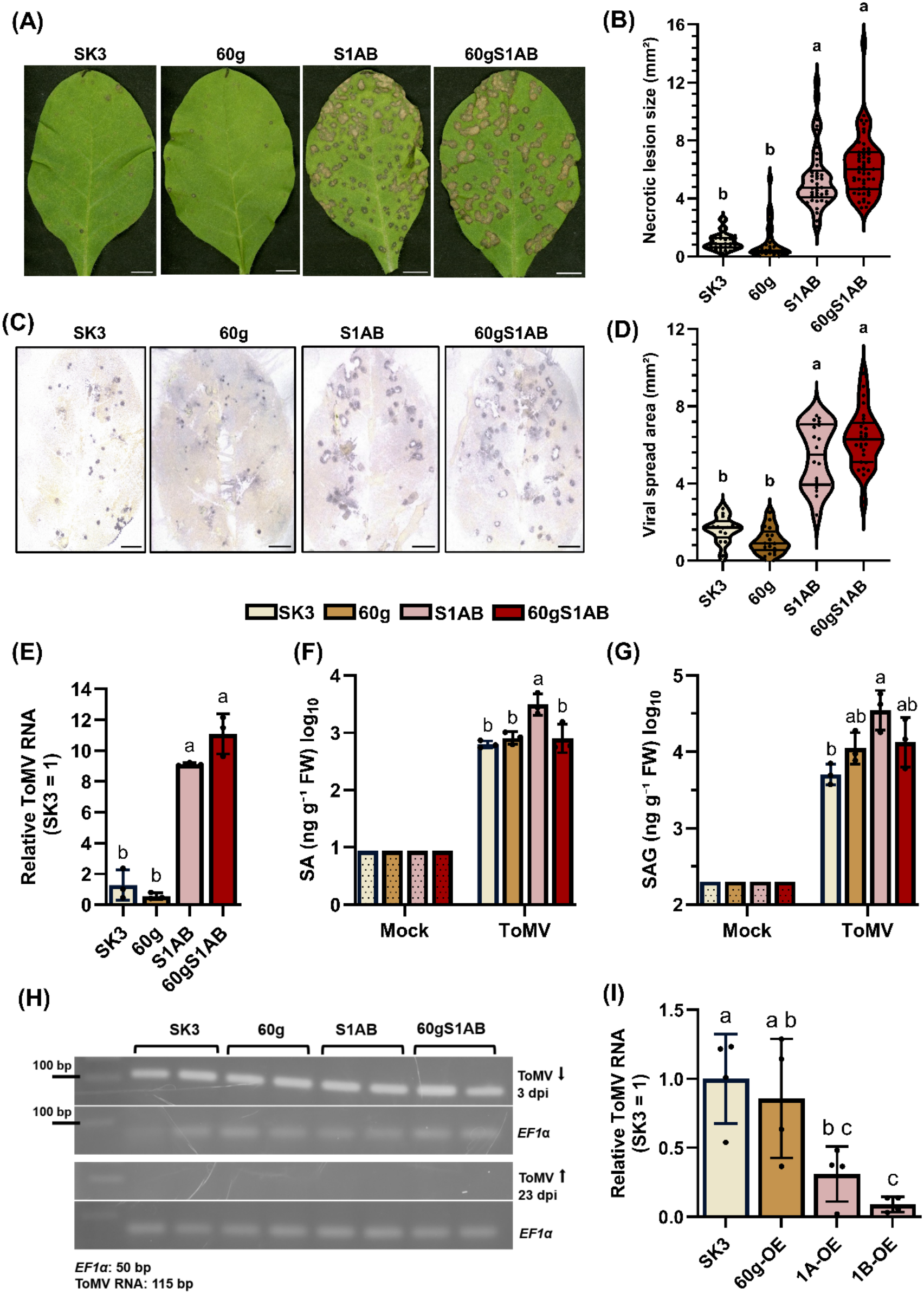
Evaluation of ToMV resistance in SK3 and transgenic lines. **(A)** Representative symptoms of the fourth leaves of SK3 and KD lines (60g, S1AB, 60gS1AB) at 7 dpi with 0.5 μg mL⁻¹ ToMV. Scale bars, 1 cm. **(B)** Quantification of necrotic lesion size (mm²) using ImageJ. In the violin plots, dots represent individual lesions, and the three lines indicate the median and the interquartile range. **(C)** Representative tissue print immunoblots detecting ToMV coat protein in inoculated leaves at 6 dpi following inoculation with 0.5 μg mL⁻¹ ToMV. Scale bars, 1 cm. **(D)** Quantification of ToMV-positive viral spread area (mm²) in the blots. Each dot represents an individual ToMV-positive area measured from immunoblots. **(E)** Relative ToMV RNA accumulation at 3 dpi in leaves inoculated with 10 μg mL⁻¹ ToMV, quantified by RT-qPCR using *NtEF1α* as an internal reference gene. Data are shown relative to SK3. **(F, G)** Endogenous levels of SA and salicylic acid 2-O-β-D-glucoside (SAG) in mock- and ToMV (10 μg mL⁻¹)-inoculated plants at 3 dpi, quantified using LC–Q-TOF MS. Data are shown as log₁₀-transformed ng g⁻¹ fresh weight (FW) values. Patterned bars indicate mock samples in which SA and SAG were not detected and represent the lowest calibration standards with detectable peaks (equivalent to 8.7 and 200 ng g⁻¹ FW, respectively), rather than measured concentrations. **(H)** RT-PCR detection of ToMV RNA in upper uninoculated leaves. The fourth leaves were inoculated with 1 μg mL⁻¹ ToMV. Small parts of inoculated leaves were sampled to confirm the infection at 3 dpi, and at 23 dpi systemic tissue samples were harvested from the second uppermost leaves. Two independent biological replicates per genotype are shown. *NtEF1α* was amplified as an internal reference control to evaluate cDNA integrity. **(I)** Relative ToMV RNA accumulation at 5 dpi in OE plant leaves inoculated with 5 μg mL⁻¹ ToMV, quantified by RT-qPCR as in (E). Plants were sprayed with 10 µM Est 24 h before and after ToMV inoculation. Values represent means ± SD from three biological replicates in (E) and for ToMV-inoculated samples in (F, G), and four biological replicates in (I). Statistical significance was determined by one-way ANOVA followed by Tukey’s post-hoc test (B, D–G, I). Mock samples in (F, G) were excluded from statistical analysis. Different letters indicate statistically significant differences among groups (*P* < 0.05). Experiments were repeated at least three times with similar results.

We next examined whether *NtSARD1* paralogs are also required for resistance to PMMoV, another tobamovirus incompatible with *N′* plants (Sekine *et al*., 2012). Plants were infiltrated with *Agrobacterium* carrying a vector containing the PMMoV genome, and viral spread was assessed by tissue blot immunoassay using an anti-PMMoV coat protein antibody. As in ToMV infection, S1AB and 60gS1AB leaves showed more intense PMMoV staining than SK3 and 60g (Fig. S5D, E), confirming the *NtSARD1* paralogs’ crucial role in *N′*-mediated local resistance to tobamoviruses.

SA deficiency reportedly compromises *N* gene-mediated resistance to TMV, leading to enlarged necrotic lesions and increased viral dispersal (Chivasa & Carr, 1998). Therefore, we next examined whether the compromised ToMV resistance in S1AB and 60gS1AB plants was associated with reduced SA accumulation. At 3 dpi, ToMV infection increased both free SA and SAG accumulation in all genotypes (Fig. 2F, G). Notably, SA and SAG levels were significantly higher in S1AB than in SK3 and comparable to SK3 in 60gS1AB (Fig. 2F, G). These results indicate that compromised ToMV resistance, manifested by increased local virus spread in S1AB and 60gS1AB, is not attributable to reduced SA or SAG accumulation at this time point.

### Overexpression of *NtSARD1A* and *NtSARD1B* enhances resistance to ToMV

To confirm the contributions of *NtSARD1A*, *NtSARD1B*, and *NtCBP60g* to *N′*-mediated resistance to ToMV, we generated transgenic SK3 plants expressing each transcription factor under the control of an Est-inducible promoter (Fig. S6A). RT-qPCR analysis revealed increased transcript accumulation of the corresponding genes 48 h after Est infiltration compared with mock-treated plants, confirming the responsiveness of the inducible expression system (Fig. S6B). Transgenic plants were treated with Est by spraying and mechanically inoculated with ToMV 24 h later. At 5 dpi, *NtSARD1A*-OE and *NtSARD1B*-OE lines showed no visible necrotic lesions and significantly reduced ToMV RNA accumulation compared with SK3 (Fig. 2I; Fig. S6C). In contrast, *NtCBP60g*-OE plants showed no significant difference in viral RNA accumulation relative to SK3. These findings provide additional evidence that *NtSARD1A* and *NtSARD1B* positively regulate *N′*-mediated antiviral resistance.

### *NtSARD1*-dependent antiviral resistance is likely SA-independent

Because *AtSARD1* and *AtCBP60g* have been shown to play crucial roles in regulating SA pathways and defense responses, we examined the transcriptional responses of defense-related genes in SK3 and KD lines following high-dose inoculation (10 µg mL⁻¹) with ToMV. Expression analysis confirmed downregulation of the target genes in the corresponding KD lines, particularly at 3 dpi (Fig. 3A–C). *NtSARD1A* and *NtSARD1B* expression remained unaffected in 60g plants, but S1AB plants showed stronger *NtCBP60g* induction than SK3 throughout the time course. These results indicate that the elevated *NtCBP60g* expression in S1AB plants did not compensate for their compromised ToMV resistance (Fig. 2A), supporting distinct contributions of the *NtSARD1* paralogs and *NtCBP60g* to antiviral defense.

**Figure 3.**
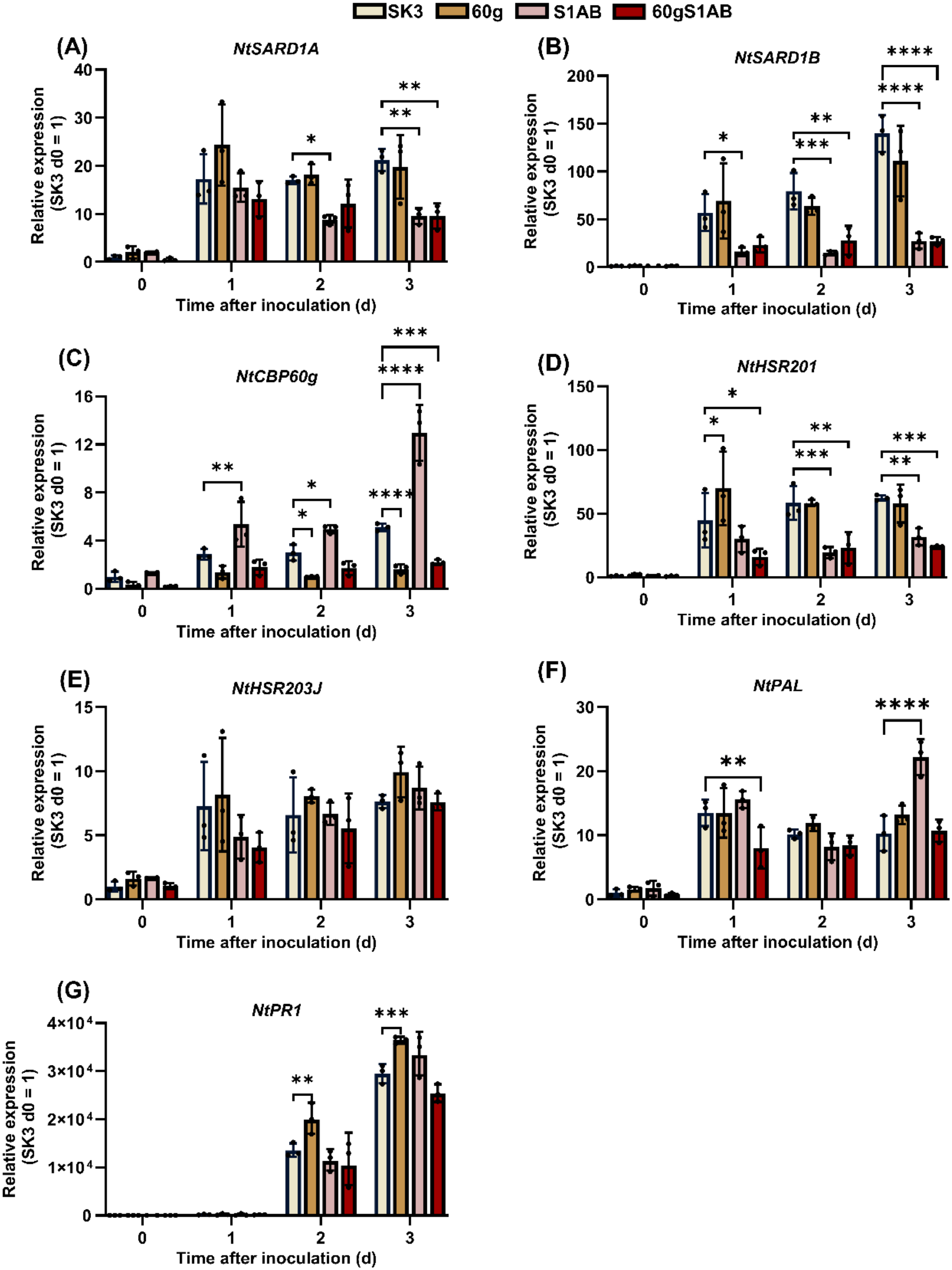
Time-course gene expression analysis following ToMV inoculation. Relative expression levels of *NtSARD1A* **(A)**, *NtSARD1B* **(B)**, *NtCBP60g* **(C)**, *NtHSR201* **(D)**, *NtHSR203J* **(E)**, *NtPAL* **(F)** and *NtPR1* **(G)** in the fourth leaves of SK3, 60g, S1AB, and 60gS1AB plants at 0, 1, 2, and 3 dpi with 10 μg mL⁻¹ ToMV. Expression levels were determined by RT-qPCR using *NtEF1α* as the internal reference gene and are shown relative to SK3 at 0 dpi. Values represent means ± SD from three biological replicates, each analyzed with three technical replicates. Dots indicate independent biological replicates. Statistical significance was determined by two-way ANOVA followed by Dunnett’s post-hoc test. Asterisks indicate significant differences compared with SK3 at the same time point (*, *P* < 0.05; **, *P* < 0.01; ***, *P* < 0.001; ****, *P* < 0.0001).

The SA biosynthesis genes *NtHSR201* and *NtHSR203J* are reportedly regulated by *NtCBP60g* and *NtSARD1* (Takagi *et al*., 2022). *NtHSR201* and *NtHSR203J* were strongly induced after ToMV inoculation in SK3 plants (Fig. 3D, E). *NtHSR203J* expression showed similar induction patterns across the genotypes, whereas *NtHSR201* induction was significantly attenuated in S1AB and 60gS1AB plants but remained unaffected in 60g plants (Fig. 3D, E), suggesting that the *NtSARD1* paralogs positively regulate *NtHSR201* expression during ToMV infection. The expression of another SA biosynthetic gene, *NtPAL*, was also strongly induced by ToMV challenge. Although *NtPAL* expression in the 60gS1AB line was lower than in other genotypes at 1 dpi, it did not differ from SK3 at later time points. Notably, *NtPAL* expression in the S1AB line was higher than in other lines at 3 dpi (Fig. 3F). These findings at 3 dpi were consistent with SA and SAG accumulation levels in the KD lines: unaffected in 60g and 60gS1AB, and elevated in S1AB (Fig. 2F, G). We also tested the expression of *NtPR1*, a marker gene of SA signaling. *NtPR1* was strongly induced after ToMV inoculation in all genotypes, particularly at 2 and 3 dpi (Fig. 3G). The sustained induction of SA biosynthetic and responsive genes in S1AB and 60gS1AB plants, despite their compromised antiviral resistance, suggests an uncoupling between *NtSARD1*-dependent resistance and SA-associated defense responses during ToMV infection.

It has been well documented that exogenous SA treatment enhances virus resistance in plants (Malamy *et al*., 1990; Naylor *et al*., 1998). To further characterize the relationship between the SA pathway and the virus resistance regulated by *NtSARD1* paralogs, we sprayed plants with SA one day before ToMV inoculation and assessed whether the compromised resistance of S1AB and 60gS1AB plants was restored to levels comparable to those of SK3. The effectiveness of SA treatment was confirmed in SK3 control plants by the induction of *NtSARD1A, NtSARD1B,* and *NtPR1* at 24 h post-treatment (Fig. 4A, B). However, *NtCBP60g* expression remained unchanged. Furthermore, SA-pretreated SK3 plants accumulated less ToMV RNA than mock-pretreated plants (Fig. 4C), confirming the antiviral effect of SA treatment. In SK3 and 60g plants, SA pretreatment resulted in substantially smaller lesions, indicating enhanced local ToMV restriction (Fig. 4D, E). In contrast, exogenous SA failed to fully restore *N′*-mediated resistance in S1AB and 60gS1AB plants: the lesions in SA-pretreated leaves remained much larger than those in mock-pretreated SK3 and 60g plants.

**Figure 4.**
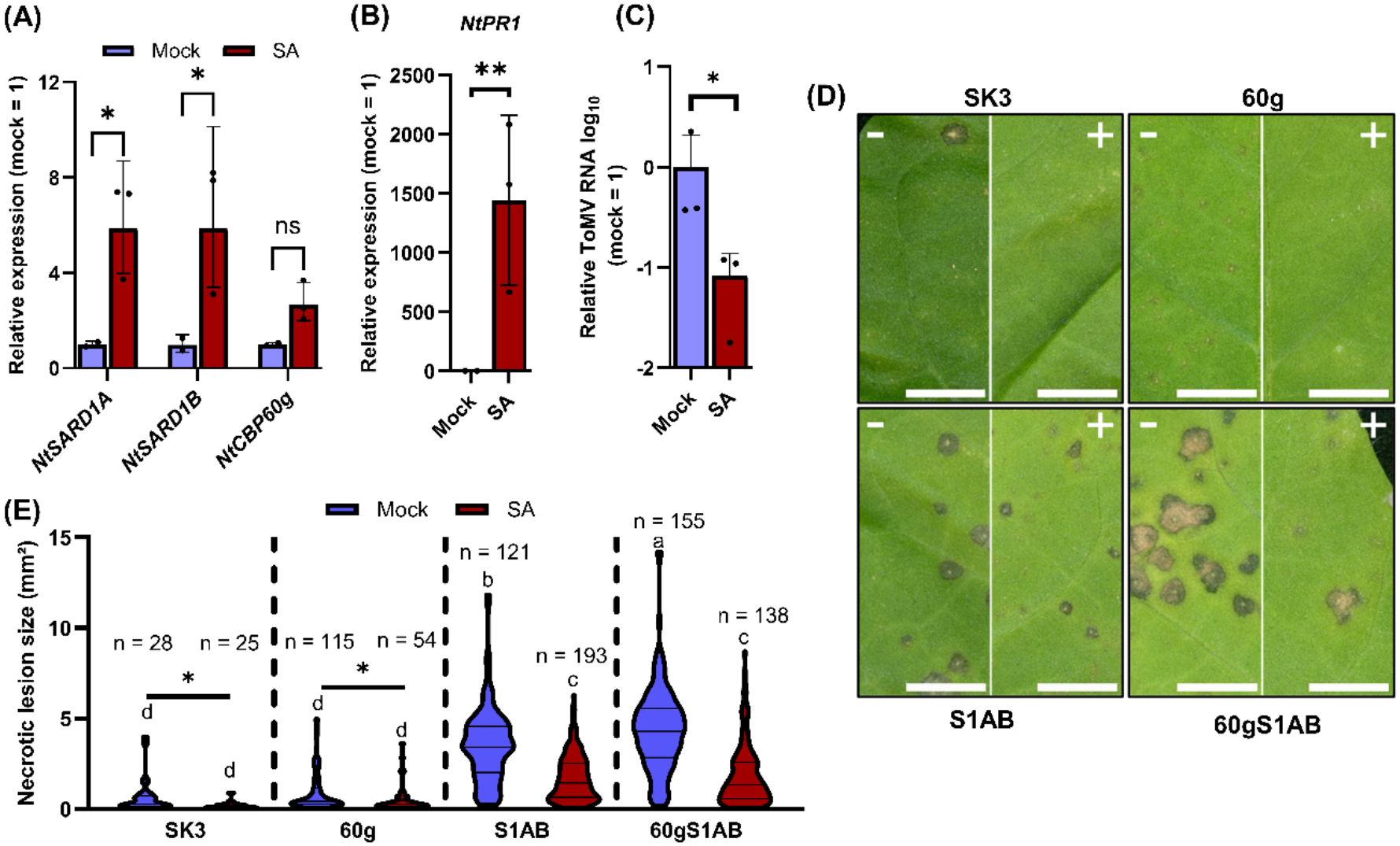
Exogenous SA partially rescues compromised ToMV resistance in S1AB and 60gS1AB plants. **(A)** Relative expression levels of *NtSARD1A*, *NtSARD1B*, and *NtCBP60g* in SK3 following mock or SA (1 mM) spray treatment at 24 h. **(B)** Relative expression level of *NtPR1* under the same conditions. **(C)** Relative ToMV RNA accumulation in SK3 plants pre-treated with mock or SA (1 mM) at 10 dpi with ToMV (1 μg mL⁻¹), quantified by RT-qPCR and presented on a log₁₀ scale relative to mock controls. **(D)** Representative symptoms at 7 dpi with ToMV (1 μg mL⁻¹). Mock (-) or SA (+; 1 mM) was sprayed 1 day before virus inoculation. **(E)** Quantification of necrotic lesion size (mm²) using ImageJ. Total numbers of analyzed lesions (n) are indicated above each plot. Values in (A–C) represent means ± SD from three biological replicates, except for the mock treatment in (A), for which two biological replicates were analyzed. Statistical significance was determined by two-way ANOVA followed by Tukey’s post-hoc test (A) and unpaired t-tests (B, C). Asterisks indicate statistically significant differences among groups (*, *P* < 0.05; **, *P* < 0.01); ns, not significant. For panel (E), statistically significant differences between mock and SA treatments within SK3 and 60g were determined by unpaired t-tests and are indicated by asterisks (*, *P* < 0.05), while differences across all genotype-treatment combinations were determined by two-way ANOVA followed by Tukey’s post-hoc test; different letters indicate significant differences among groups.

Collectively, these results suggest that *NtSARD1* paralogs may contribute to antiviral resistance through additional mechanisms, potentially involving SA-independent defense components.

### *NtSARD1* paralogs may serve as a hub of antiviral transcription network

To gain insight into the critical role of *SARD1* in antiviral resistance, transcriptomes were compared across genotypes under mock- and ToMV-inoculated conditions. Principal component analysis supported a clear difference between two groups, one comprising SK3 and 60g and the other comprising S1AB and 60gS1AB, which corresponds to their contrasting antiviral resistance phenotypes (Fig. S7A). Many genes were commonly up- or down-regulated by virus infection in all four genotypes (Fig. S7B, C); thus, we focused on the comparison between genotypes: expression in each KD line was compared with that in SK3 in both mock- and ToMV-inoculated groups (Fig. 5A–C; Fig. S7D, E). The sets of genes expressed at higher (Log_2_FC > 1, p-value < 0.05) and lower levels (Log_2_FC < -1, p-value < 0.05) than in SK3 are hereafter referred to as Up- and Dn-sets of each genotype, respectively (Supplementary data 1‒6). The gene sets from mock- and ToMV-inoculated plants were given the prefixes M_ and T_. *Arabidopsis* gene IDs assigned to tobacco coding gene candidates in the gene sets by BLAST search were subjected to GO enrichment analysis. The *Arabidopsis* SARD1 target gene set (Sun *et al*., 2015) was also included in the analysis. Several GO terms were significantly overrepresented in both T_Up- and T_Dn-sets of S1AB and 60gS1AB (Fig. 5D, E).

**Figure 5.**
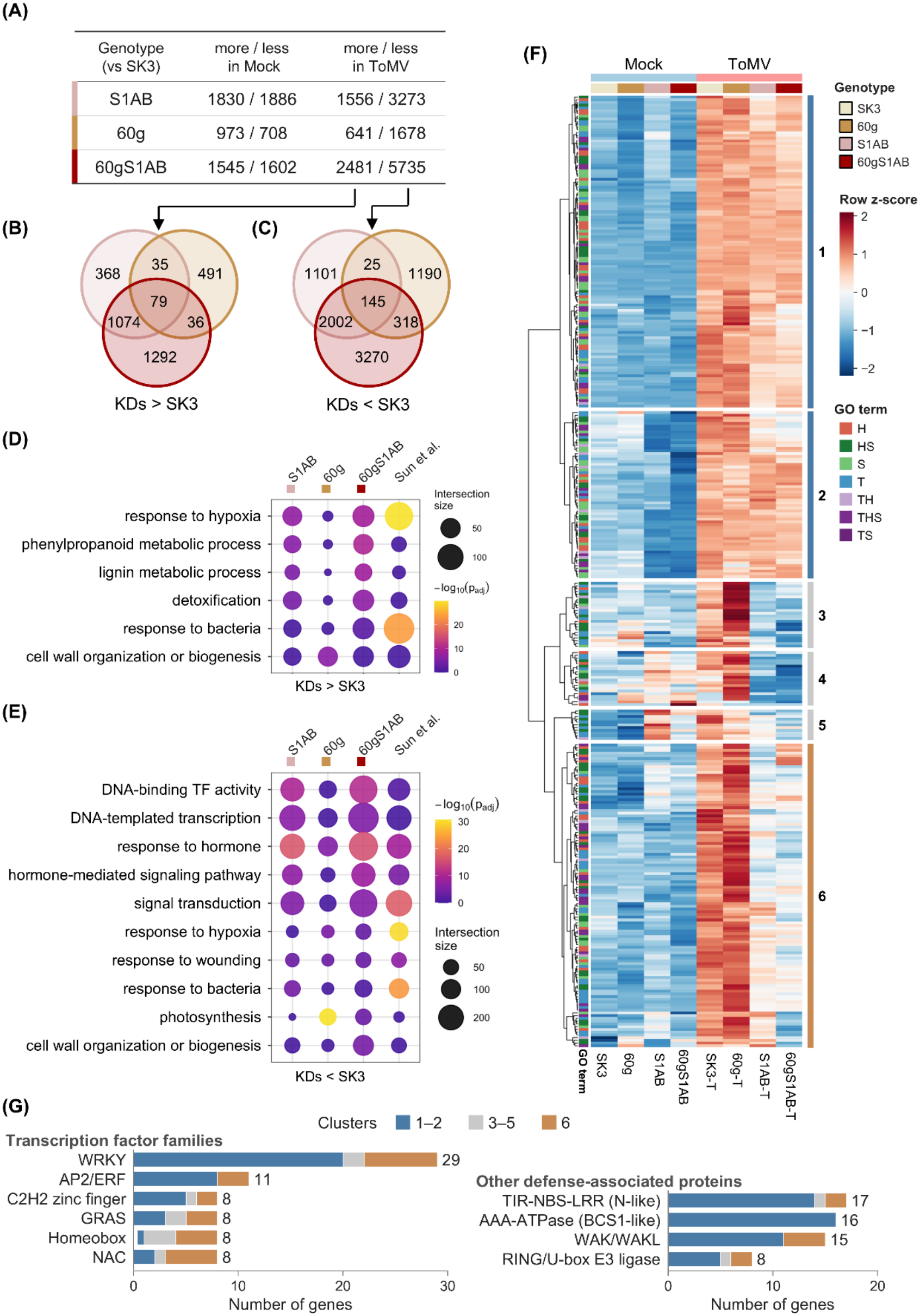
Transcriptome analyses of ToMV-infected SK3 and KD plants. Plants were inoculated with ToMV (10 µg mL⁻¹), and samples were collected at 3 dpi for RNA-seq analysis. **(A)** Numbers of differentially expressed genes (DEGs) in S1AB, 60g, and 60gS1AB plants relative to SK3 under mock- and ToMV-inoculated conditions. (B, C) Venn diagrams showing the relationships of DEGs expressed more **(B)** or less **(C)** in the KD lines than in SK3 following ToMV inoculation. (D, E) Gene Ontology (GO) enrichment analysis of DEGs expressed more **(D)** and less **(E)** in the KD lines, alongside the reference gene set from Sun et al. (2015). Dot size represents the number of genes associated with each GO term, and dot color indicates the statistical significance of enrichment expressed as −log₁₀(Padj). **(F)** Heatmap showing the expression profiles of selected DEGs associated with one or more of transcriptional regulation (T), hormone responses (H), and signal transduction (S) in SK3 and the KD lines under mock- and ToMV-inoculated conditions. The color scale represents relative gene expression levels, with red and blue indicating higher and lower expression, respectively. Plant lines and GO terms assigned to each gene are shown in color codes, explained on the right. **(G)** Distribution of genes encoding transcription factors and other defense-associated proteins potentially regulated by *NtSARD1* paralogs across the expression clusters shown in (F). Only protein families represented by at least eight genes are shown. Colors indicate cluster membership, and numbers at the end of each bar indicate the total number of genes within each protein family.

To identify candidates for *NtSARD1*-dependent antiviral resistance genes (SdVRs), we proposed two hypotheses: first, an SdVR is upregulated by SARD1 after infection and actively inhibits virus replication or spread, and second, an SdVR is a susceptibility gene that is downregulated by SARD1 after infection, thereby reducing virus replication or spread. The genes in the T_Dn- and T_Up-sets of S1AB and 60gS1AB, especially those common to both genotypes (2002 genes in the T_Dn-set and 1074 genes in the T_Up-set; Fig. 5B, C), are therefore expected to be SdVR candidates for the first and second hypotheses, respectively.

The GO terms enriched in T_Dn-sets of S1AB and 60gS1AB included DNA-binding transcription factor activity, DNA-templated transcription, response to hormone, hormone-mediated signaling pathway, and signal transduction (Fig. 5E). A non-redundant list of 341 genes was selected as a set of SdVR candidates based on their expression profiles and assignment to the GO terms DNA-templated transcription (Fig. S8A), response to hormone, or signal transduction (Fig. S9) in the T_Dn-sets of S1AB and 60gS1AB (Fig. 5F; Supplementary data 7). A small part of them overlaps with the reported AtSARD1 targets (Fig. S7F) (Sun *et al*., 2015). These genes were classified into six clusters exhibiting three expression patterns: genes upregulated after ToMV infection to a slightly lesser extent than SK3 (clusters 1 and 2), genes downregulated after ToMV infection (clusters 3–5), and genes only slightly induced after ToMV infection (cluster 6). More than half of the genes in cluster 6 encoded transcription factors belonging to defense-related families, such as WRKY and ERF (Fig. 5G). These results suggest that *NtSARD1* paralogs govern antiviral resistance through regulating downstream TFs. Of the 341 genes, however, 197 genes were not assigned to transcription-related GO terms and code for disease resistance-like proteins, various protein kinases, and mitochondrial ATPases (Fig. 5G), representing additional candidates for future functional characterization.

In addition to GO enrichment analysis, we searched the T_Dn- and T_Up-sets merged with the annotation table (Supplementary data 1–6). We found several SdVR candidates, including those homologous to the Gibberellic Acid Stimulated Transcript (GAST) gene, UDP-glycosyltransferase, and NLRs (Fig. S10), overexpression of which reportedly enhanced antiviral resistance (He *et al*., 2017; Jiang *et al*., 2018; Mao *et al*., 2026). However, no clearly annotated genes associated with other antiviral defense mechanisms, such as RNA silencing and callose deposition, were identified among these candidates.

The SdVR candidates under the second hypothesis are likely to be susceptibility genes (Fig. S8B). We searched for known tobamovirus susceptibility genes, *TOM1*, *TOM2*, *ARL8*, pectin methylesterase, myosin XI, *TOR1* and 2 (Garcia-Ruiz, 2018). Among them, only myosin XI homologs were found in the candidate gene set. However, their infection-associated downregulation was marginal, providing limited support for the second hypothesis (Fig. S10).

### *NtCBP60g* plays a role in infection-associated growth suppression

An activated plant immune system typically results in suppressed plant growth due to resource reallocation (Chai *et al*., 2026). Uninfected 24-day-old plants, which we used for ToMV inoculation, exhibited comparable morphology and leaf sizes across the genotypes (Fig. 6A, B). While evaluating virus resistance after ToMV infection, we observed that 60g plants were taller than plants of the other genotypes at 23 dpi (Fig. 6C). Also, 60g plants had developed floral buds approximately 15 days earlier than SK3 plants (Fig. 6D, E; Fig. S11A).

**Figure 6.**
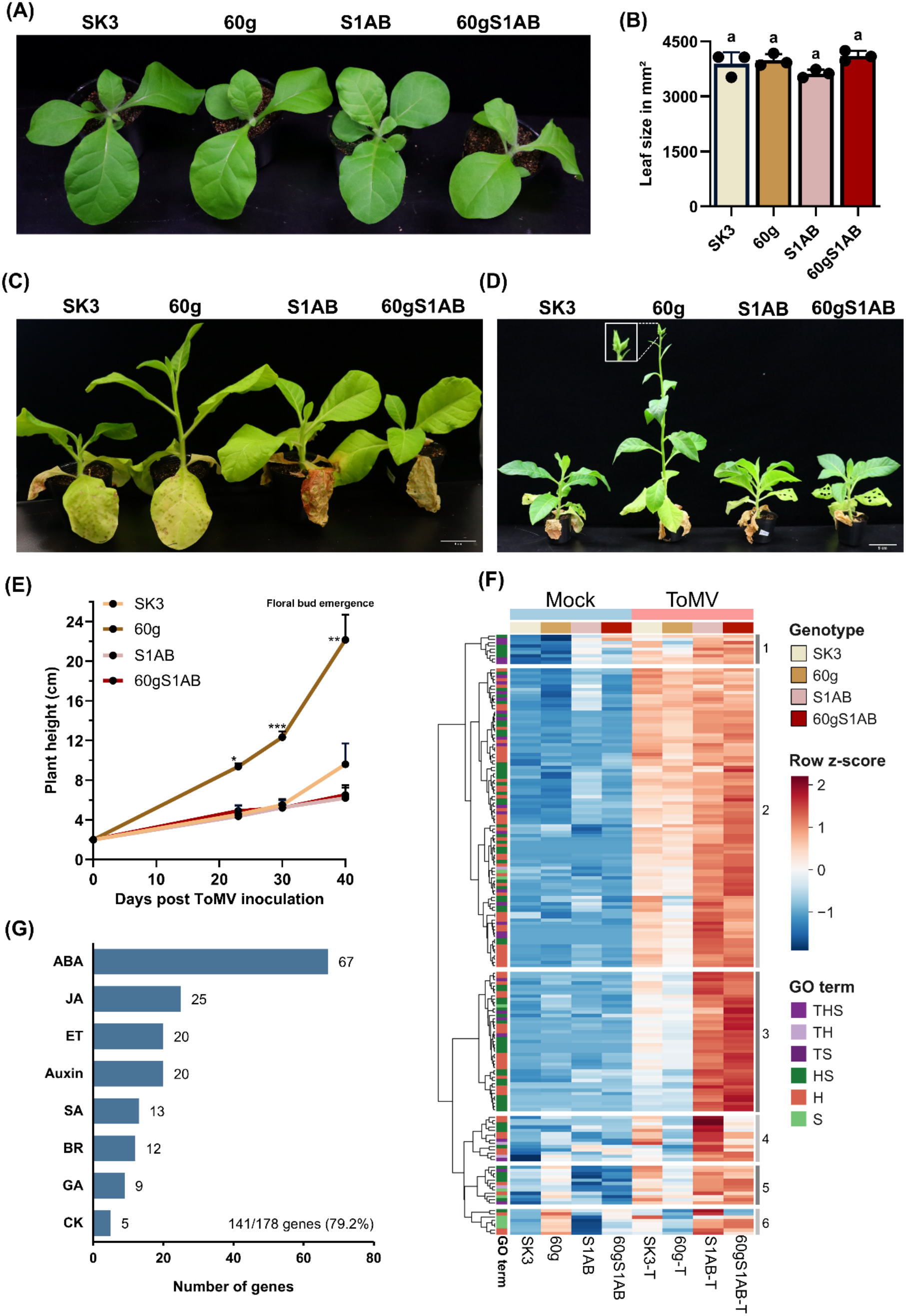
Knockdown of *NtCBP60g* alleviates infection-associated growth suppression. **(A)** Representative images of 24-day-old SK3, 60g, S1AB, and 60gS1AB plants before ToMV inoculation. **(B)** Quantification of leaf area before ToMV inoculation using ImageJ. **(C)** Representative photographs of SK3 and the KD lines at 23 dpi, and **(D)** at 40 dpi with 1 µg mL⁻¹ ToMV on three leaves per plant. **(E)** Temporal changes in plant height of SK3 and the KD lines following ToMV inoculation of three leaves per plant. Floral bud emergence in 60g plants was observed at 40 dpi. **(F)** Heatmap showing the expression profiles of selected genes exhibiting distinct expression patterns in 60g plants compared with the other genotypes under mock and ToMV-inoculated conditions. Data were collected and analyzed as in Fig. 5F. **(G)** Distribution of phytohormone-related annotations among the 178 genes shown in (F). Only hormone categories represented by at least five genes are shown. Genes associated with multiple phytohormones were counted in each corresponding category. ABA, abscisic acid; JA, jasmonic acid; ET, ethylene; SA, salicylic acid; BR, brassinosteroids; GA, gibberellins; CK, cytokinins. Values in (B) and (E) represent means ± SD from three biological replicates. Statistical significance was determined by one-way ANOVA followed by Tukey’s post-hoc test (B) and two-way ANOVA followed by Dunnett’s post-hoc test (E). Different letters indicate statistically significant differences among genotypes (*P* < 0.05). Asterisks indicate significant differences between 60g and SK3 at the same time point (*, *P* < 0.05; **, *P* < 0.01; ***, *P* < 0.001).

The results indicate that the incompatible interaction with ToMV suppressed growth and floral development, and these negative effects were mitigated in 60g plants; in other words, they suggest that *NtCBP60g* plays a negative role in plant development after host-pathogen interaction.

ToMV infection reduced the expression of *NtFT5*, a flowering-associated *FLOWERING LOCUS T* (FT)-like gene in tobacco (Schmidt *et al*., 2020), at 3 dpi (Fig. S11B), suggesting that a cue for developmental suppression had already been generated in the inoculated leaf by 3 dpi. Therefore, we analyzed transcriptome data to link *NtCBP60g* with the negative regulation of plant development. The 178 ToMV-induced genes in T_Dn-sets of 60g, which were not induced or were induced to a lesser extent in 60g than in SK3 (Fig. 6F), included 141 genes annotated with diverse phytohormone-associated functions, including 67 genes annotated to abscisic acid (ABA) signaling and 20 or more annotated to ethylene or jasmonic acid (JA) signaling (Supplementary data 8; Fig. 6G). Additional genes expressed at lower levels in ToMV-infected 60g plants than in SK3 included homologs of *C-TERMINALLY ENCODED PEPTIDE 14* and *INFLORESCENCE DEFICIENT IN ABSCISSION*, which have been reported to regulate development (Butenko *et al*., 2003; Huang *et al*., 2025). In 60g and 60gS1AB plants, we also found that many photosynthetic genes were further downregulated as compared to SK3 and S1AB (Fig. S12A), which may affect reactive oxygen production. Accordingly, expression of oxidative stress response genes was differentially regulated in 60g plants compared to other genotypes upon infection (Fig. S12B), suggesting that redox status has a role in growth suppression. Although it remains unclear which of these regulatory pathways plays a major role in the infection-associated suppression of growth and floral development, our observations collectively suggest that *NtCBP60g* contributes to developmental suppression in tobacco pathogenesis. It is notable that those potential *NtCBP60g* targets are barely found among AtSARD1 targets (Fig. S7F) (Sun *et al*., 2015).

### *NtCBP60g* and *NtSARD1* redundantly contribute to antibacterial resistance but not to SA accumulation

Given the well-established roles of *CBP60g* and *SARD1* in SA-mediated bacterial resistance in *Arabidopsis*, we examined the contribution of *NtSARD1* paralogs and *NtCBP60g* to bacterial immune responses in *N. tabacum*. We infiltrated SK3 and the KD plants with Pst, which induced a hypersensitive response-like reaction in the infiltrated region of SK3 leaves (Fig. 7A). At 8 hpi with Pst infection, we confirmed strong downregulation of the target genes in the KD lines (Fig. 7B–D). The weaker suppression of *NtSARD1A* expression following ToMV inoculation, particularly at 1 dpi (Fig. 3A), may be attributable to the RNA silencing suppressor activity of ToMV (Kubota *et al*., 2003). The expression of the SA biosynthetic genes *NtHSR201* and *NtHSR203J* was reduced in S1AB and 60gS1AB plants, although both genes were strongly induced in SK3 and 60g plants after Pst infiltration (Fig. 7E, F). However, *NtPAL* induction did not differ significantly among SK3 and the KD lines (Fig. 7G). Consistent with the downregulation of *NtHSR201* and *NtHSR203J*, S1AB and 60gS1AB plants showed significantly reduced SA accumulation as compared with SK3 and 60g plants, although they still produced higher levels of SA than mock-infected plants (Fig. 7H). Both the DNA-based qPCR assay and the growth assay revealed that only 60gS1AB plants exhibited higher Pst growth than SK3 plants (Fig. 7I, J). These results collectively suggest that *NtSARD1* paralogs, but not *NtCBP60g*, contribute to SA production, while both are needed for antibacterial defense in tobacco.

**Figure 7.**
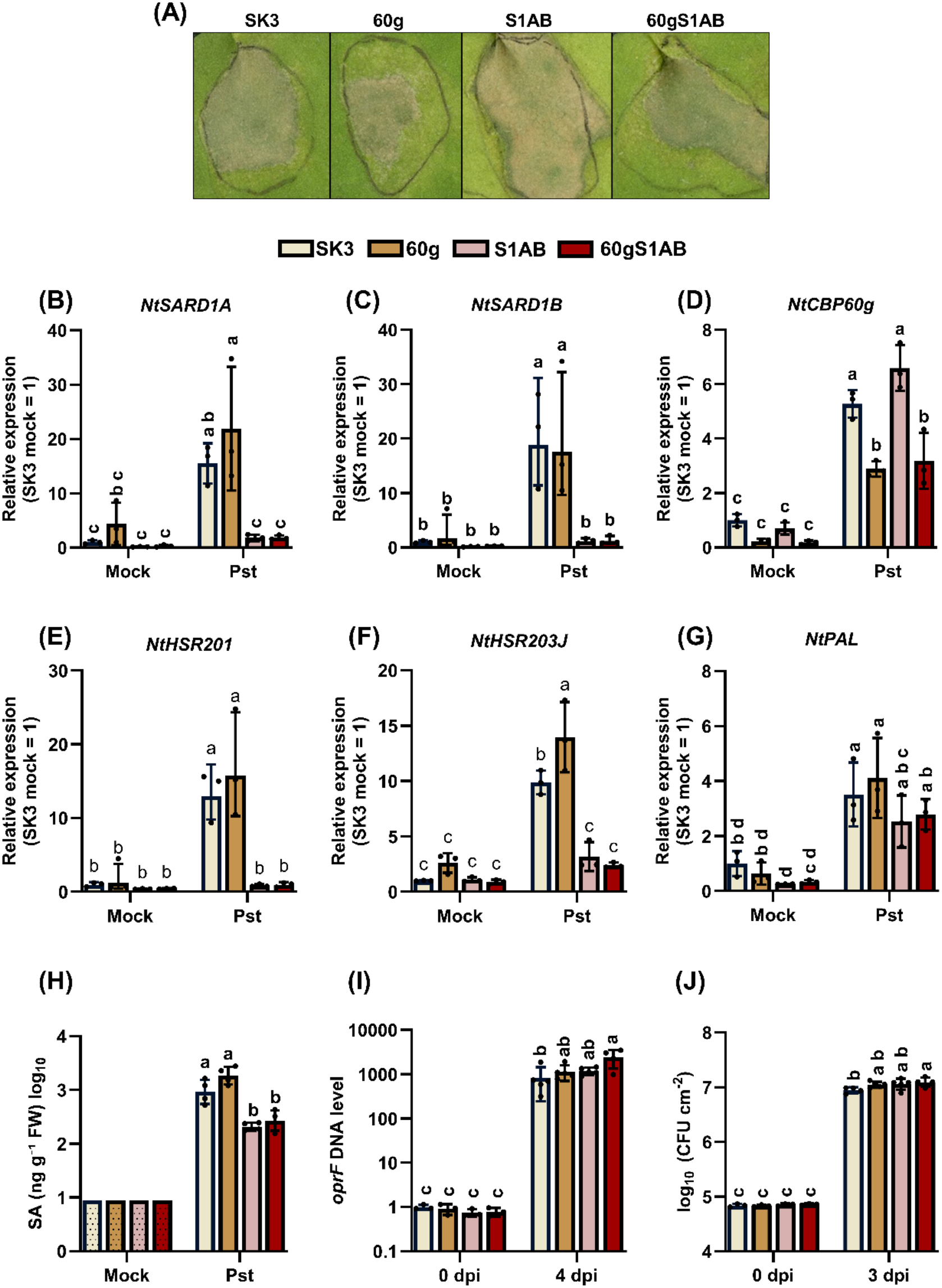
Responses to Pst infiltration in SK3 and knockdown lines. **(A)** Representative symptoms of SK3, 60g, S1AB, and 60gS1AB leaves infiltrated with Pst at OD₆₀₀ = 0.01 and photographed at 3 dpi. **(B**–**G)** Relative expression levels of *NtSARD1A* **(B)**, *NtSARD1B* **(C)**, *NtCBP60g* **(D)**, *NtHSR201* **(E)**, *NtHSR203J* **(F)** and *NtPAL* (G) in mock- and Pst-infiltrated leaves at 8 hpi following infiltration with Pst at OD₆₀₀ = 0.2, determined by RT-qPCR as in Fig. 1 and shown relative to SK3 mock. **(H)** SA levels in mock- and Pst-infiltrated plants at 8 h following infiltration with Pst at OD₆₀₀ = 0.02, quantified using LC-MS and shown as log₁₀-transformed ng g⁻¹ fresh weight (FW) values. SA levels in mock-infiltrated plants were below the detection limit and were assigned a value of 8.7 ng g⁻¹ FW for graphical representation only. **(I)** Relative bacterial DNA accumulation in Pst-infiltrated leaves (OD₆₀₀ = 0.0001) at 0 and 4 dpi, quantified by qPCR using *oprF* as a bacterial marker and *Nia-1* as an endogenous reference gene, then shown relative to SK3 at 0 dpi. **(J**) *In planta* quantification of bacterial growth using the colony-forming unit method. Pst was infiltrated in fourth leaves (OD₆₀₀ = 0.0001) and samples were harvested at 0 and 3 dpi. Data are presented as log₁₀ (CFU cm⁻²). Values represent means ± SD. Statistical significance was determined by two-way ANOVA (B–G, I, J) or one-way ANOVA (H, Pst-infiltrated plants only), followed by Tukey’s post-hoc test; different letters indicate statistically significant differences among groups (*P* < 0.05). Experiments were repeated at least twice with similar results.

## Discussion

In the present study, we investigated the functions of *NtCBP60g* and the *NtSARD1* paralogs in tobacco immunity, with a particular focus on antiviral resistance. Our results reveal distinct contributions of these TFs to antiviral resistance and to infection-associated growth suppression.

### Differential contribution of *NtCBP60g* and *NtSARD1* in plant immunity

AtCBP60g and AtSARD1 act redundantly in *Arabidopsis* immunity, but they differ in their expression dynamics, with *AtCBP60g* contributing earlier and *AtSARD1* becoming more prominent later during infection (Truman & Glazebrook, 2012). In addition, both genes are transcriptionally induced by SA treatment, with *AtSARD1* showing particularly strong SA inducibility at 1 h post-treatment (Ding *et al*., 2018). In contrast, our results indicate that *NtSARD1* paralogs and *NtCBP60g* are differentially regulated: both *NtSARD1* paralogs were induced by ToMV, Pst, Psg, and SA, whereas *NtCBP60g* induction was generally weaker. Only *NtSARD1A* was significantly induced by flg22 (Fig. 1; Fig. S1). Likewise, suppression by MeJA was specific to *NtSARD1* paralogs (Fig. 1). These findings prompted us to investigate their functions across different pathosystems.

The functional analyses using KD and OE plants demonstrated a prominent and specific role for the *NtSARD1* paralogs in *N′*-mediated resistance to ToMV. S1AB and 60gS1AB KD plants developed enlarged necrotic local lesions and exhibited increased ToMV spread and accumulation, whereas silencing *NtCBP60g* had no detectable effect on local ToMV resistance (Fig. 2A–E). OE lines of *NtSARD1A* and *NtSARD1B*, but not *NtCBP60g*, showed enhanced resistance to ToMV, further confirming the positive role of *NtSARD1* paralogs in antiviral resistance (Fig. 2; Fig. S6). Similar results were observed following PMMoV infection (Fig. S5D, E). The elevated expression of *NtCBP60g* in S1AB plants did not compensate for their compromised ToMV resistance (Fig. 2, 3C). Together, these results confirm the important regulatory role of *NtSARD1* in the *N′*-mediated resistance.

Unlike antiviral defense, antibacterial resistance was significantly compromised only in 60gS1AB plants (Fig. 7). The results are consistent with partially redundant functions, as reported in *Arabidopsis* (Wang *et al*., 2011). Thus, their functional contributions appear to depend on the pathosystem, although the roles of AtCBP60g and AtSARD1 in *Arabidopsis* antiviral defense remain to be elucidated.

### Differential contribution of *NtCBP60g* and *NtSARD1* to pathogen-induced SA accumulation

AtCBP60g and AtSARD1 have been shown to act redundantly in regulating SA biosynthesis during PTI and ETI (Wang *et al*., 2009, 2011; Zhang *et al*., 2010). During ToMV-triggered ETI, SA accumulated in all genotypes, including S1AB and 60gS1AB, which showed compromised ToMV resistance (Fig. 2F, G). In S1AB, SA levels were even higher than in other genotypes, suggesting possible compensatory regulation involving NtCBP60g or other factors. Transcriptome analysis revealed that PAL pathway genes were comparably induced in all four genotypes, with slightly attenuated induction in 60g plants (Fig. S13), suggesting a potential contribution of *NtCBP60g* to SA biosynthesis regulation. In S1AB and 60gS1AB plants, *NtHSR201* was highly induced, but to a significantly lesser extent than in SK3 and 60g plants (Fig. 3D), suggesting the partial involvement of *NtSARD1* paralogs in SA regulation. Nevertheless, SA accumulation in the KD plants was maintained, suggesting that additional regulators may sustain SA accumulation during antiviral ETI.

In contrast to antiviral ETI, SA accumulation was partially dependent on *NtSARD1* paralogs during Pst-induced non-host resistance (Fig. 7H). Consistently, induction of SA biosynthetic genes *NtHSR201* and *NtHSR203J* was significantly suppressed in S1AB and 60gS1AB plants (Fig. 7E, F), suggesting an important role for *NtSARD1* paralogs in SA regulation during this interaction, consistent with previous findings (Dai *et al*., 2024). KD of *NtCBP60g*, however, did not reduce Pst-induced SA accumulation. These observations collectively suggest that *NtSARD1* paralogs and *NtCBP60g* play distinct roles in tobacco immunity, in contrast to the largely overlapping roles of their *Arabidopsis* homologs.

### The relationship between SA and CBP60 TFs in tobacco immunity

In *N. tabacum* carrying the TMV-resistance gene *N*, SA depletion by *nahG* expression or disruption of SA signaling through *SABP2* silencing impaired the containment of TMV, leading to enlarged or spreading necrotic lesions and systemic viral spread (Chivasa & Carr, 1998; Kumar & Klessig, 2003). In contrast, ToMV resistance was weakened rather than abolished in S1AB and 60gS1AB plants, in which systemic infection was not detected. Considering the established antiviral function of SA in both resistant and susceptible hosts (Chivasa *et al*., 1997), unaffected SA accumulation in those plants may contribute to this systemic barrier. However, S1AB and 60gS1AB plants formed enlarged necrotic lesions despite the presence of SA: free SA and SAG accumulated in 60gS1AB plants to levels comparable to those in SK3 and to even higher levels in S1AB (Fig. 2F, G). Furthermore, S1AB and 60gS1AB plants showed larger lesion sizes than SK3 or 60g after external SA treatment (Fig. 4D, E). Taken together, these results indicate that SA is not sufficient for local restriction of ToMV and suggest that the *NtSARD1* paralogs contribute to local virus containment downstream of or independently of SA.

In contrast to antiviral ETI, Pst resistance was significantly affected only in 60gS1AB plants (Fig. 7I, J), while SA accumulation was affected in both S1AB and 60gS1AB (Fig. 7H). These results suggest that *NtCBP60g* plays a role in antibacterial defense, which is distinct from SA production. The comparison of two pathosystems reveals differential contributions of *NtSARD1* and *NtCBP60g*. These differences may reflect the contrasting biology of an obligately intracellular virus and an extracellular hemibiotrophic bacterium, or, more likely, differences in immune programs: ETI to ToMV and non-host resistance to Pst. For example, the robust SA output during ETI may reflect the interconnected defense network that ETI activates (Tsuda *et al*., 2009).

### Functional differentiation of CBP60g and SARD1

An evolutionary study of the CBP60 family proteins showed that the immune regulator subfamilies CBP60g and SARD1 evolved rapidly across major eudicot lineages, suggesting that their regulatory target gene sets have diversified during evolution (Zheng *et al*., 2022). Although AtCBP60g and AtSARD1 share largely overlapping targets in antibacterial resistance (Sun *et al*., 2015; Perrar *et al*., 2026) (Fig. 8A), our results suggest that *NtCBP60g* and *NtSARD1* paralogs play distinct roles: only the *NtSARD1* paralogs substantially contribute to antiviral resistance (Fig. 8B). In addition, *NtSARD1* paralogs play a role in the regulation of SA biosynthesis during Pst infection. In contrast, *NtCBP60g* was suggested to have roles in infection-associated negative regulation of plant development. Consistent with these distinct phenotypic contributions, transcriptome analyses suggest that they regulate different sets of targets (Fig. 5, 6).

**Figure 8.**
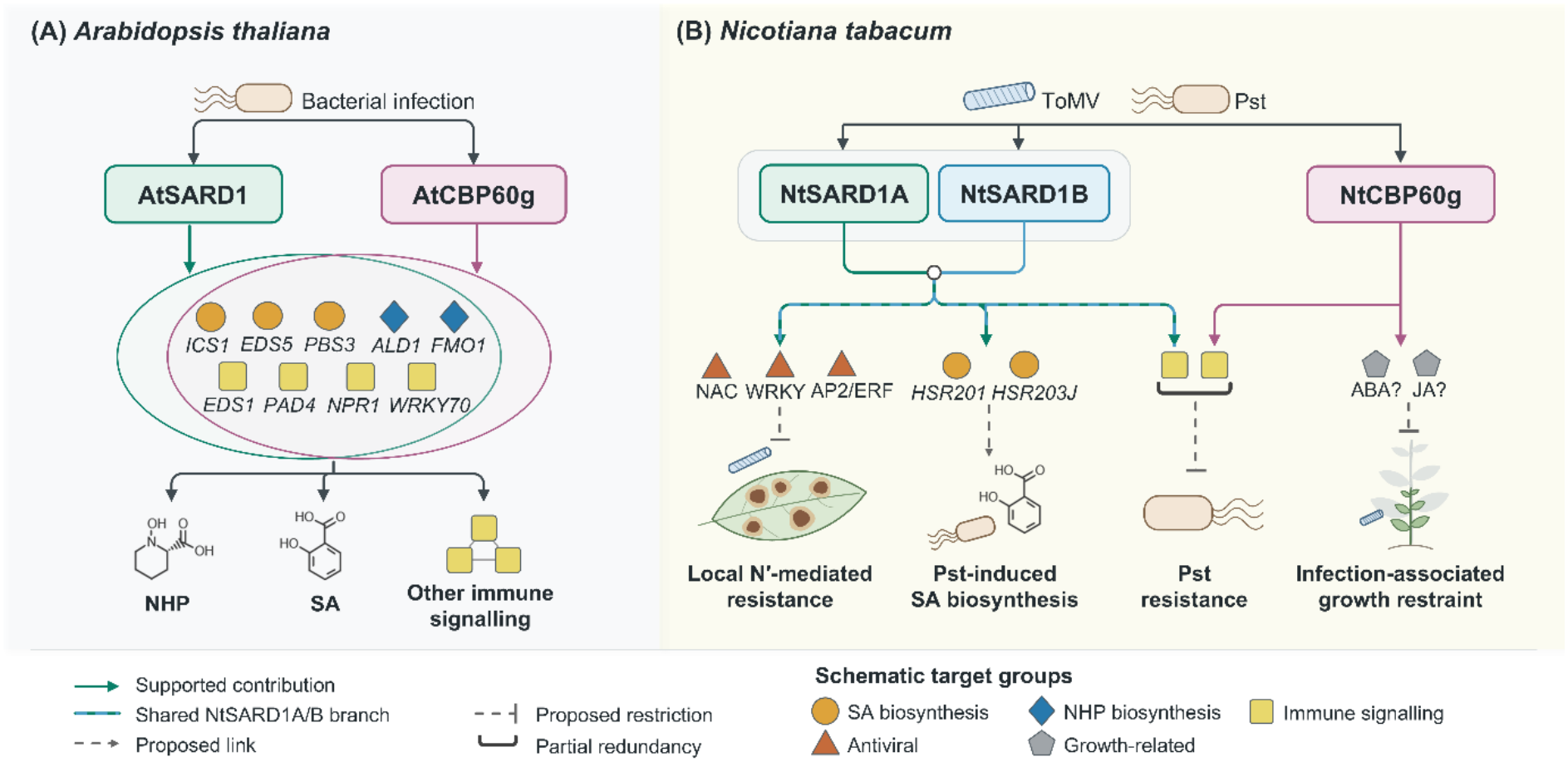
Working model for the functional differentiation of SARD1 and CBP60g orthologs in plant immunity. **(A)** In *Arabidopsis*, AtSARD1 and AtCBP60g regulate largely overlapping sets of SA-associated defense genes and function redundantly. **(B)** In tobacco, NtSARD1A and NtSARD1B make the major contribution to local *N’*-mediated antiviral defense and pathogen-induced SA biosynthesis, whereas the NtSARD1 paralogs and NtCBP60g contribute partially redundantly to antibacterial resistance. NtCBP60g may additionally participate in the regulation of infection-associated growth suppression.

Transcriptome analyses revealed that several genes induced during antiviral ETI were not upregulated in S1AB and 60gS1AB plants. Among the selected candidates, genes encoding TFs, including members of the WRKY, ERF, GRAS, and NAC families, were overrepresented. WRKY TFs represent promising candidates because they have been repeatedly described as playing roles in defense responses, including in antiviral resistance (Liu *et al*., 2004; Viswanath *et al*., 2023). Overexpression of the candidates, including TFs and others, in the S1AB plants could identify the true SdVR and elucidate the detailed mechanism of antiviral resistance. Likewise, our transcriptome analysis identified candidate phytohormone- and redox-associated pathways potentially involved in alleviating growth suppression in 60g plants, including ABA-, ethylene-, and JA-associated pathways. Attenuated expression of hormone-associated genes may contribute to, or result from, sustained growth. Future studies with hormone treatments and genetic complementation would help clarify the mechanisms underlying infection-associated developmental control. Collectively, our findings reveal context-dependent specialization of CBP60-family immune regulators, with functional differentiation potentially shaped by plant species, pathogen type, and the plant–pathogen interaction. NtSARD1 paralogs and NtCBP60g share only a small fraction of predicted targets with AtSARD1 (Fig. S7F). Thus, although NtSARD1 and AtSARD1 are structurally well-conserved orthologs that both act as immunoregulatory TFs, they appear to regulate distinct sets of downstream genes. This suggests that immune regulators can diverge substantially in function through lineage-specific evolution, even among structurally conserved orthologs. Further studies of CBP60 and other immune regulator families across diverse species and pathosystems will reveal how prevalent such context-dependent specialization is across plant taxa.

## Acknowledgements

This work was supported in part by JST SPRING, Japan, Grant Number JPMJSP2162 to H.E.S.B., and JSPS KAKENHI, Grant Number 23K05243 to K.K.

## Author contributions

K.K. conceptualized and designed the study, supervised the research, acquired funding, and critically reviewed and edited the manuscript. H.E.S.B. performed most experiments, generated the 60g and 60gS1AB lines, developed experimental methodologies, curated and analyzed the data, and wrote the original draft and revised the manuscript together with K.K. H.N. optimized the methodology for phytohormone quantification and assisted with the analyses. O.O.U. generated the S1AB lines and critically reviewed the manuscript. Y.F. and H.G. generated the OE lines. H.K. contributed to supervision and critically reviewed the manuscript. T.Y. critically reviewed the manuscript and provided scientific input. All authors reviewed and approved the final version.

## Data availability

All data required to evaluate the conclusions of this study are available within the paper and its supporting information. The raw RNA-seq reads generated in this study have been deposited in the DDBJ Sequence Read Archive (DRA) under BioProject accession number PRJDB46395.

## Supporting information

Fig. S1 Expression analysis of transcription factors in SK3 plants following SA and flg22 infiltration.

Fig. S2 Phylogenetic relationships and conserved domain architecture of CBP60g and SARD1 proteins.

Fig. S3 Hairpin RNA constructs used to knock down the *NtCBP60g* and *NtSARD1* genes.

Fig. S4 Generation and evaluation of *NtSARD1* and *NtCBP60g* knockdown lines.

Fig. S5 Evaluation of ToMV and PMMoV resistance in SK3 and knockdown lines.

Fig. S6 Evaluation of ToMV resistance in OE lines.

Fig. S7 Supplementary data from RNA sequencing data analyses.

Fig. S8 Heatmaps of differentially expressed transcription factor genes in the comparison of KD lines with SK3.

Fig. S9 Heatmaps of differentially expressed genes assigned to response to hormone (A, B) and signal transduction (C) in the comparison of KD lines with SK3.

Fig. S10 Dot plots for expression of SdVR candidates examined.

Fig. S11 Knockdown of *NtCBP60g* alleviates infection-associated growth suppression.

Fig. S12 Heatmaps of selected photosynthetic (A) and oxidative stress response (B) genes.

Fig. S13 Heatmap of SA biosynthetic gene candidates in mock- and ToMV-inoculated SK3 and KD lines.

Table S1 Accession numbers of genes analyzed in this study.

Table S2 Primers used for plasmid construction.

Table S3 Primers used for gene expression analysis and virus detection and quantification.

Supplementary Data 1. T_Up-set of 60g plants.

Supplementary Data 2. T_Up-set of S1AB plants.

Supplementary Data 3. T_Up-set of 60gS1AB plants.

Supplementary Data 4. T_Dn-set of 60g plants.

Supplementary Data 5. T_Dn-set of S1AB plants.

Supplementary Data 6. T_Dn-set of 60gS1AB plants.

Supplementary Data 7. 341 SdVR candidates selected for Fig. 5F.

Supplementary Data 8. 178 selected genes for Fig. 6F.

