## Supporting Information (Figures S1-S13 and Tables S1-S3) for "Distinct roles of SARD1 paralogs and CBP60g in tobacco immunity"


The following Supporting Information is available for this article:

#### Supporting information

Fig S1. Expression analysis of transcription factors in SK3 plants following SA and flg22 infiltration.

Fig S2. Phylogenetic relationships and conserved domain architecture of CBP60g and SARD1 proteins.

Fig S3. Hairpin RNA constructs used to knock down the *NtCBP60g* and *NtSARD1* genes.

Fig S4. Generation and evaluation of *NtSARD1* and *NtCBP60g* knockdown lines.

Fig S5. Evaluation of ToMV and PMMoV resistance in SK3 and knockdown lines.

Fig S6. Evaluation of ToMV resistance in OE lines.

Fig S7. Supplementary data from RNA sequencing data analyses.

Fig S8. Heatmaps of differentially expressed transcription factor genes in the comparison of KD lines with SK3.

Fig S9. Heatmaps of differentially expressed genes assigned to response to hormone (A, B) and signal transduction (C) in the comparison of KD lines with SK3.

Fig S10. Dot plots for expression of SdVR candidates examined.

Fig S11. Knockdown of *NtCBP60g* alleviates infection-associated growth suppression

Fig S12. Heatmaps of selected photosynthetic (A) and oxidative stress response (B) genes.

Fig S13. Heatmap of SA biosynthetic gene candidates in mock- and ToMV-inoculated SK3 and KD lines.

Table S1. Accession numbers of genes analyzed in this study.

Table S2. Primers used for plasmid construction.

Table S3. Primers used for gene expression analysis and virus detection and quantification.

**Fig S1. Expression analysis of TFs in SK3 plants following SA and flg22 infiltration.**
**(A)** Relative expression levels of *NtSARD1A*, *NtSARD1B*, and *NtCBP60g* in SK3 leaves at 2 h after infiltration with SA (500 μM) or mock solution. **(B–E)** Relative expression levels of *NtWRKY29* **(B)**, *NtSARD1A* **(C)**, *NtSARD1B* **(D)**, and *NtCBP60g* **(E)** in SK3 leaves at 1, 3, and 8 h after infiltration with flg22 (100 nM) or scrambled peptide control (Scr). Expression levels were determined as in Fig. 1. Data are shown relative to mock-treated controls (A), or relative to Scr at 1 h (B−E). Values represent means ± SD. Statistical significance was determined by unpaired t-tests; asterisks indicate significant differences between treatments at each time point (*, $P < 0.05$; ***, $P < 0.001$; ****, $P < 0.0001$); ns, not significant.

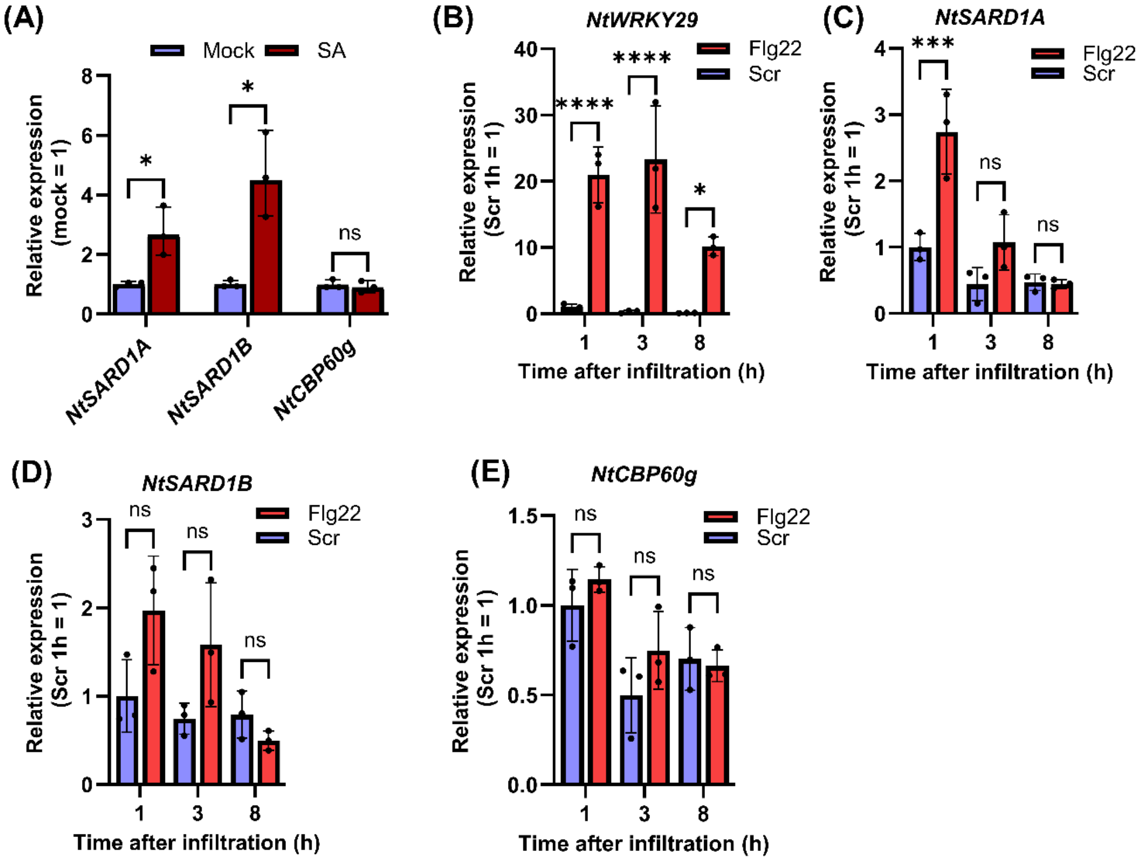

**Fig S2. Phylogenetic relationships and conserved domain architecture of CBP60g and SARD1 proteins.**

**(A)** Maximum likelihood phylogenetic tree of CBP60g and SARD1 orthologs constructed in MEGA11 using MUSCLE-aligned amino acid sequences. Node values indicate bootstrap support from 1000 replicates. The tree was visualized and annotated using iTOL. Sectors of the CBP60g, SARD1, SARD1A and SARD1B clades are colored as shown on the top left. *N. tabacum* NtCBP60g, NtSARD1A and NtSARD1B proteins are highlighted. **(B)** Conserved domain architecture of CBP60g and SARD1 proteins in *Arabidopsis* (At) and tobacco (Nt). Bars and blocks represent full-length proteins drawn to scale, and HMMER matches to the indicated CBP60 family domains, respectively. The first and last residue numbers of the domains are shown in the blocks. Total protein length is shown on the right in amino acids (aa).

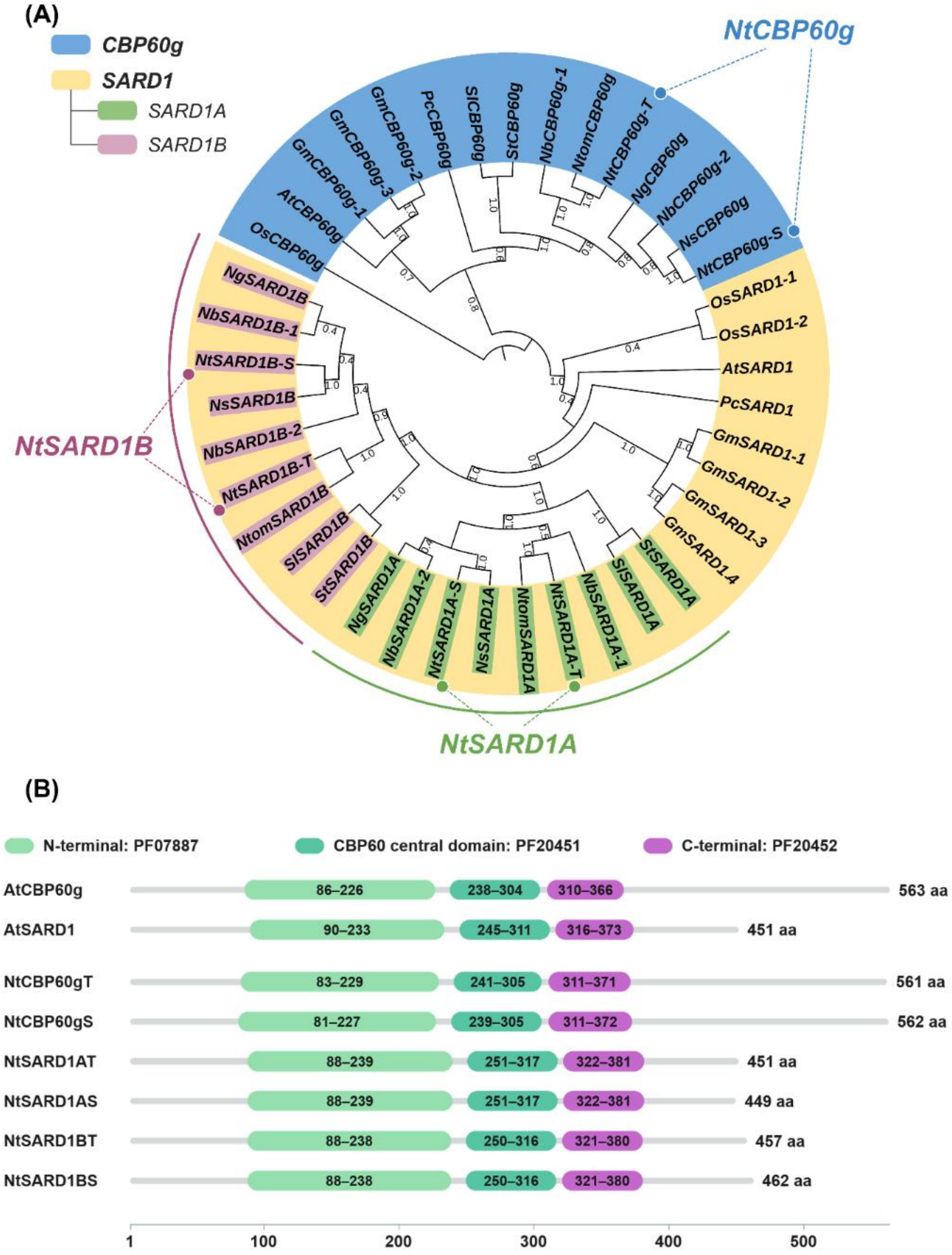

(A)
CBP60g
SARD1
SARD1A
SARD1B
NtCBP60g
NtSARD1B
NtSARD1A
OsCBP60g
AtCBP60g
GmCBP60g-1
GmCBP60g-3
GmCBP60g-2
PcCBP60g
SlCBP60g
StCBP60g
NbCBP60g-1
NtomCBP60g
NtCBP60g-T
NgCBP60g
NbCBP60g-2
NsCBP60g
NtCBP60g-S
OsSARD1-1
OsSARD1-2
AtSARD1
PcSARD1
GmSARD1-1
GmSARD1-2
GmSARD1-3
GmSARD1.4
StSARD1A
SlSARD1A
NbSARD1A-1
NtSARD1A-T
NtomSARD1A
NsSARD1A
NtSARD1A-S
NbSARD1A-2
NgSARD1A
StSARD1B
SlSARD1B
NtomSARD1B
NtSARD1B-T
NbSARD1B-2
NsSARD1B
NtSARD1B-S
NbSARD1B-1
NgSARD1B
1.0
1.0
0.7
0.6
0.8
1.0
1.0
1.0
1.0
0.8
0.8
0.8
1.0
0.4
1.0
0.4
1.0
1.0
1.0
0.6
1.0
1.0
1.0
1.0
0.5
1.0
1.0
0.4
1.0
1.0
1.0
0.9
0.4
1.0
0.4
0.4
(B)
N-terminal: PF07887
CBP60 central domain: PF20451
C-terminal: PF20452
AtCBP60g 86–226 238–304 310–366 563 aa
AtSARD1 90–233 245–311 316–373 451 aa
NtCBP60gT 83–229 241–305 311–371 561 aa
NtCBP60gS 81–227 239–305 311–372 562 aa
NtSARD1AT 88–239 251–317 322–381 451 aa
NtSARD1AS 88–239 251–317 322–381 449 aa
NtSARD1BT 88–238 250–316 321–380 457 aa
NtSARD1BS 88–238 250–316 321–380 462 aa
1 100 200 300 400 500

**Fig S3. Hairpin RNA constructs used to knock down the *NtCBP60g* and *NtSARD1* genes.**

Sequences corresponding to the target regions used in the hairpin RNA constructs are shown. The *NtCBP60gT* and *NtCBP60gS* fragments are colored in orange and green, respectively. The *NtSARD1BS*, *NtSARD1BT*, *NtSARD1AS*, and *NtSARD1AT* fragments are shown in pink, dark blue, blue, and green, respectively. The black region corresponds to the GUS spacer.

#### *NtCBP60g* hairpin RNA construct

TGAACTCTTCCTCAGTCCAGTCTTCTCGATCATTGGGATTAAATTCCCCATTAAGCACTACCACACTAACTTTTACTGAAGAT
ATGGGTCCAGATGTTATTCTCTGGTTGGAACTAGTATCATACAAGACAACTTTAATGGGCTTATTGTCCACATTTTCTACTTT
ACTACCGGTGAAAAGGGTAGAAGGAAGTGTATCCTCAAAATGTAGCTGAATAGCCCTGGATTGAGTAGTCTCCTCCTCATTA
AGTGAGGATCTCAGGGTTGATTGAAGTGTTCTCTCAATCTCTTCACGCACCCATTTTCGGATTGAGGGCTCCAGCCTTAGT
GCAAGTTCTTGTGGAGAAGAATAACTCCTTAACCCTGTAAAAAGGGGCGAACAGTTCCTGATTAACCACAAACCGTTCTACT
TTACTGGCTTTGGTCGTCATGAAGATGCGGACTTGCGTGGCAAAGGATTCGATAACGTGCTGATGGTGCACGACCACGCAT
TAATGGACTGGATTGGGGCCAACTCCTACCGTACCTCGCATTACCCTTACGCTGAAGAGATGCTCGACTGGGCAGATGAAC
ATGGCATCGTGGTGATTGATGAAACTGCTGCTGTCGGCTTTAACCTCTCTTTAGGCATTGGTTTCGAAGCGGGCAACAAGC
CGAAAGAACTGTACAGCGAAGAGGCAGTCAACGGGGAAACTCAGCAAGCGCACTTACAGGCGATTAAAGAGCTGATAGCG
CGTGACAAAAACCACCCAAGCGTGGTGATGTGGAGTATTGCCAACGAACCGGATACCCGTCCGCAAGGTGCACGGGAATAT
TTCGCGCCACTGGCGGAAGCAACGCGTAAACTCGACCCGACGCGTCCGATCACCTGCGTCAATGTAATGTTCTGCGACGCT
CACACCGATACCATCAGCGATCTCTTTGATGTGCTGTGCCCTTTTTACAGGGTTAAGGAGTTATTCTTCTCCACAAGAACTT
GCACTAAGGCTGGAGCCCTCAATCCGAAAATGGGTGCGTGAAGAGATTGAGAGAACACTTCAATCAACCCTGAGATCCTCA
CTTAATGAGGAGGAGACTACTCAATCCAGGGCTATTCAGCTACATTTTGAGGATACACTTCCTTCTACCCTTTTCACCGGTA
GTAAAGTAGAAAATGTGGACAATAAGCCCATTAAAGTTGTCTTGTATGATACTAGTTCCAACCAGAGAATAACATCTGGACC
CATATCTTCAGTAAAAGTTAGTGTGGTAGTGCTTAATGGGGAATTTAATCCCAATGATCGAGAAGACTGGACTGAGGAAGAG
TTCA

#### *NtSARD1* hairpin RNA construct

TCACAAGTAATGTAATTCTCCTTCAGAAGAAGATTCCGAGATATAACGAACTCCATTTTTAACAGGGGAACAAATATGGGCT
GAATTGACAATATTCCAATCATTGTACTCTAATGTTTGCTCAGATCCAATTGCAATCACAAGTGCACTCCTCAGCATTGTATG
CTGCAGTTGATAGGCATTCTGATGAAGCACCTTTGAAGTAATGTAATTCCCCTTCAGAAGAAGATTCTGAGATATAACGAAC
TCCATTTTCAACGGGGGAACAAATGTTTGTTGAATTAACAATATTCCAATCATTGTACTCTACTGCTTGCTCAGATCCACTTG
CAATTACAAGTGTACTCCTTCGCATTGTATGCTGCTGTTGATAGGCATTCTGTTCTCCTTGAGTAATCAGAAACCACCATTAT
GATCAGCAGGCGTGAAAATGTAGCTAGAACTATCAATCCAATCATTGTTGCAATCAACTAACTGTTCTGATGCATCTGTTAAA
ATTGCGTTCAGTTGATAGGATCGCAGCTGCTGATAAAGAACATTTGGATATTGATCCACCACTGTTTCTCCTTGAGTTAGCA
GTGGCGGCCCATTCACCCTCAGAAACCACCATTATCAGCAGGGGGCCAAATGTAGCTAGAACTAACAATCCAATCATTGTTG
TATTCAACTAATTGTTCTGATGCATCTGGCAAAGTTGCGTTCAGTTGATACGATCGCAGCATTGTCGGCTGCTGATAAAGAA
CATTCGGATATTGATCTACCACTGTTTCTCCTTGAGTTAGCAGTGCTGGCTCATGGGCGAACAGTTCCTGATTAACCACAAA
CCGTTCTACTTTACTGGCTTTGGTCGTCATGAAGATGCGGACTTGCGTGGCAAAGGATTCGATAACGTGCTGATGGTGCAC
GACCACGCATTAATGGACTGGATTGGGGCCAACTCCTACCGTACCTCGCATTACCCTTACGCTGAAGAGATGCTCGACTGG
GCAGATGAACATGGCATCGTGGTGATTGATGAAACTGCTGCTGTCGGCTTTAACCTCTCTTTAGGCATTGGTTTCGAAGCG
GGCAACAAGCCGAAAGAACTGTACAGCGAAGAGGCAGTCAACGGGGAAACTCAGCAAGCGCACTTACAGGCGATTAAAGA
GCTGATAGCGCGTGACAAAAACCACCCAAGCGTGGTGATGTGGAGTATTGCCAACGAACCGGATACCCGTCCGCAAGGTG
CACGGGAATATTTCGCGCCACTGGCGGAAGCAACGCGTAAACTCGACCCGACGCGTCCGATCACCTGCGTCAATGTAATGT
TCTGCGACGCTCACACCGATACCATCAGCGATCTCTTTGATGTGCTGTGCCATGAGCCAGCACTGCTAACTCAAGGAGAAA
CAGTGGTAGATCAATATCCGAATGTTCTTTATCAGCAGCCGACAATGCTGCGATCGTATCAACTGAACGCAACTTTGCCAGA
TGCATCAGAACAATTAGTTGAATACAACAATGATTGGATTGTTAGTTCTAGCTACATTTGGCCCCCTGCTGATAATGGTGGTT
TCTGAGGGTGAATGGGCCGCCACTGCTAACTCAAGGAGAAACAGTGGTGGATCAATATCCAAATGTTCTTTATCAGCAGCT
GCGATCCTATCAACTGAACGCAATTTTAACAGATGCATCAGAACAGTTAGTTGATTGCAACAATGATTGGATTGATAGTTCTA
GCTACATTTTCACGCCTGCTGATCATAATGGTGGTTTCTGATTACTCAAGGAGAACAGAATGCCTATCAACAGCAGCATACA
ATGCGAAGGAGTACACTTGTAATTGCAAGTGGATCTGAGCAAGCAGTAGAGTACAATGATTGGAATATTGTTAATTCAACAA
ACATTTGTTCCCCCGTTGAAAATGGAGTTCGTTATATCTCAGAATCTTCTTCTGAAGGGGAATTACATTACTTCAAAGGTGCT
TCATCAGAATGCCTATCAACTGCAGCATACAATGCTGAGGAGTGCACTTGTGATTGCAATTGGATCTGAGCAAACATTAGAG
TACAATGATTGGAATATTGTCAATTCAGCCCATATTTGTTCCCCTGTTAAAAATGGAGTTCGTTATATCTCGGAATCTTCTTCT
GAAGGAGAATTACATTACTTGTGA

**Fig S4. Generation and evaluation of *NtSARD1* and *NtCBP60g* knockdown lines.**

**(A)** Schematic representation of the hairpin RNA constructs used to generate S1AB and 60g KD lines. Gene-specific fragments were placed in sense and antisense orientations separated by a GUS spacer and driven by the PcUBI promoter. HSP ter indicates the heat shock protein terminator. **(B)** Relative expression levels of *NtSARD1A* and *NtSARD1B* in independent $T_0$ S1AB transgenic lines compared with SK3, analyzed as in Fig. 1. **(C)** Relative expression level of *NtCBP60g* in independent $T_0$ 60g transgenic lines compared with SK3. Asterisks in panels B and C indicate the selected KD lines used for further analysis. Relative expression levels of *NtSARD1A* **(D)**, *NtSARD1B* **(E)**, and *NtCBP60g* **(F)** in mock- and ToMV-inoculated (10 μg $mL^{-1}$) SK3, 60g, S1AB, and 60gS1AB plants at 3 dpi are shown relative to SK3 mock. Values represent means ± SD. Statistical significance was determined by two-way ANOVA followed by Tukey’s post-hoc test; different letters indicate statistically significant differences among groups ($P < 0.05$).

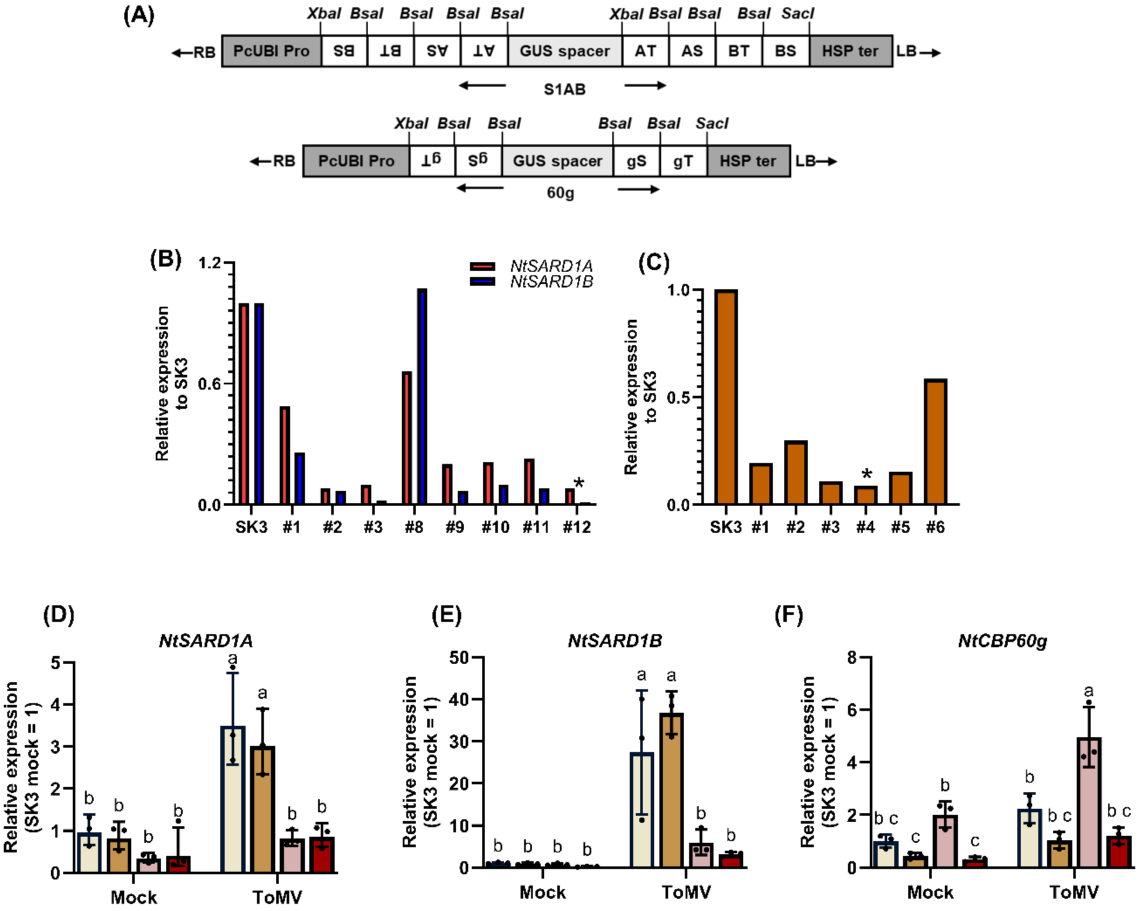

**Fig S5. Evaluation of ToMV and PMMoV resistance in SK3 and knockdown lines.**

**(A)** Quantification of ToMV-positive viral spread area in SK3, 60g #3, 60g #4, S1AB #3, and S1AB #12 plants at 7 dpi following inoculation with ToMV (0.5 μg $mL^{-1}$). Viral spread area was measured using ImageJ ($n$ = 50 virus-positive areas per line). **(B)** Representative symptoms of SK3, 60g, S1AB, and 60gS1AB leaves at 15 dpi following ToMV inoculation. **(C)** Representative tissue print immunoblots detecting ToMV coat protein in the second uppermost uninoculated leaves at 21 dpi with 1 μg $mL^{-1}$ ToMV on the fourth leaves. Semipurified ToMV was spotted onto the blank space of each blot and served as a positive control. **(D)** Representative tissue print immunoblots detecting PMMoV spread in SK3, 60g, S1AB, and 60gS1AB leaves at 10 dpi following infiltration with *Agrobacterium* harboring an expression construct of the PMMoV genome at $OD_{600} = 0.05$. **(E)** Quantification of relative color intensity from PMMoV tissue print immunoblots at 10 dpi using ImageJ software. Data are shown relative to SK3. Values represent means ± SD. Statistical significance was determined by one-way ANOVA followed by Tukey’s post-hoc test; different letters indicate statistically significant differences among groups ($P < 0.05$).

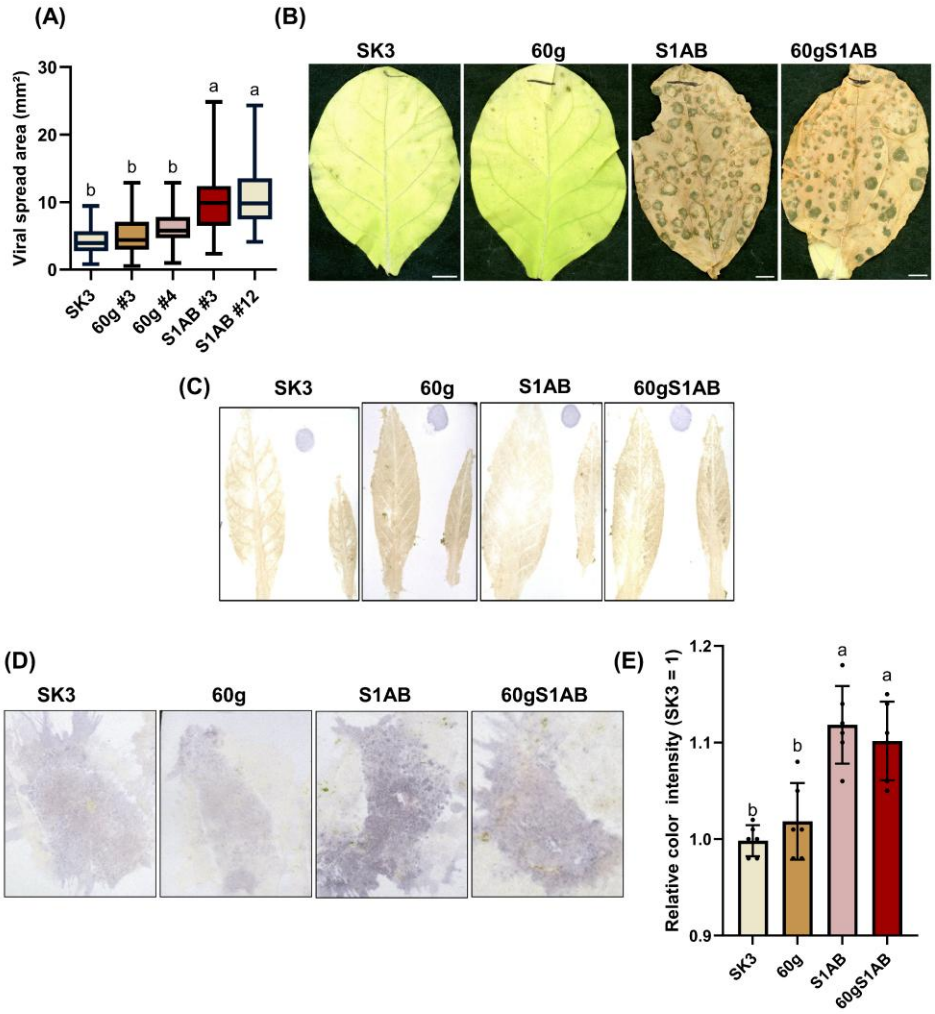

**Fig S6. Evaluation of ToMV resistance in OE lines.**

**(A)** Schematic representation of the estradiol-inducible expression constructs carrying HA-tagged *NtCBP60g*, *NtSARD1A*, or *NtSARD1B*. pLexA-min35S, LexA operators fused to the minimal cauliflower mosaic virus (CaMV) 35S promoter; HA, hemagglutinin epitope tag; 3A, terminator of the pea (*Pisum sativum*) *rbcS-3A* gene. **(B)** Relative expression of *NtCBP60g*, *NtSARD1A*, and *NtSARD1B* in the corresponding OE lines at 48 h after infiltration with 50 µM Est or mock solution. Transcript levels were normalized to the corresponding mock controls. Bars represent means ± SD, with individual biological replicates indicated by dots. **(C)** Representative phenotypes of SK3 and OE leaves following ToMV inoculation at 5 µg $mL^{-1}$. Plants were sprayed with 10 µM or 25 µM Est 24 h before and after ToMV inoculation. Photographs were taken at 5 dpi.

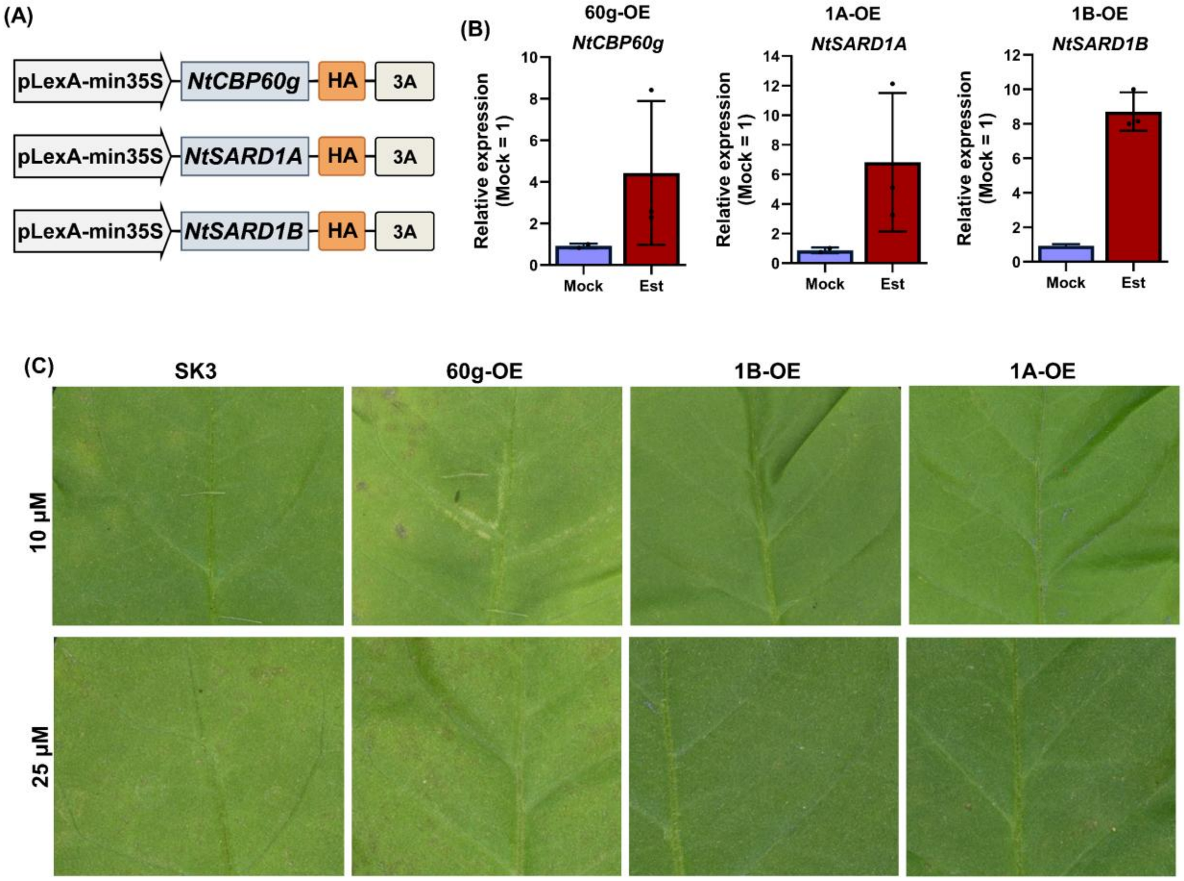

### Fig S7. Supplementary data from RNA sequencing data analyses.

**(A)** Principal component analysis of read counts from 24 samples. Normalized count data after variance-stabilized transformation were processed with the plotPCA command of R. **(B, C)** Venn diagrams of up- **(B)** and down-regulated **(C)** genes in ToMV-infected plants. Pairwise comparisons of mock- and ToMV-inoculated sample groups of 4 genotypes were done with the DESeq2 package. Up- and down-regulated genes were selected based on the $log_2$ fold changes larger than 1 (up) or smaller than -1 (down) and adjusted p-values less than 0.05. **(D, E)** Venn diagrams of genes expressed more **(D)** or less **(E)** in mock-inoculated KD lines compared to mock-inoculated SK3 as in Fig. 5B, C. **(F)** Venn diagram showing the commonality between potential targets of NtSARD1, NtCBP60g, and confirmed targets of AtSARD1 (Sun et al., 2015). The potential targets of NtSARD1 and NtCBP60g, 341 and 178 genes (supplementary data 7 and 8, respectively), were assigned 198 and 98 non-redundant *Arabidopsis* gene IDs. Numbers indicate the number of *Arabidopsis* IDs, and those in brackets denote the number of tobacco gene IDs (from supplementary data 7/8).

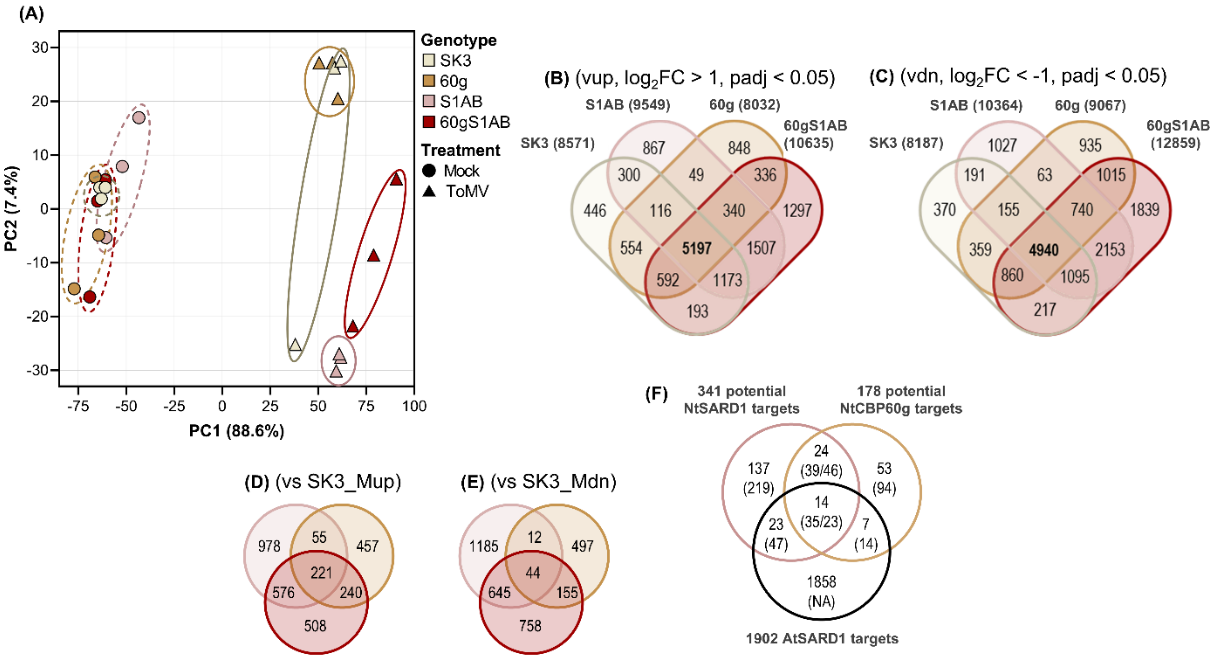

**Fig S8. Heatmaps of differentially expressed transcription factor genes in the comparison of KD lines with SK3.** Those expressed less than SK3 in either KD line were further filtered by the response to ToMV infection: up- **(A)** or down-regulated **(B)**. The genes selected for heatmaps in Fig. 5F and Fig. 6F were highlighted with yellow and purple lines. The thick bracket indicates genes that fit the second hypothesis.

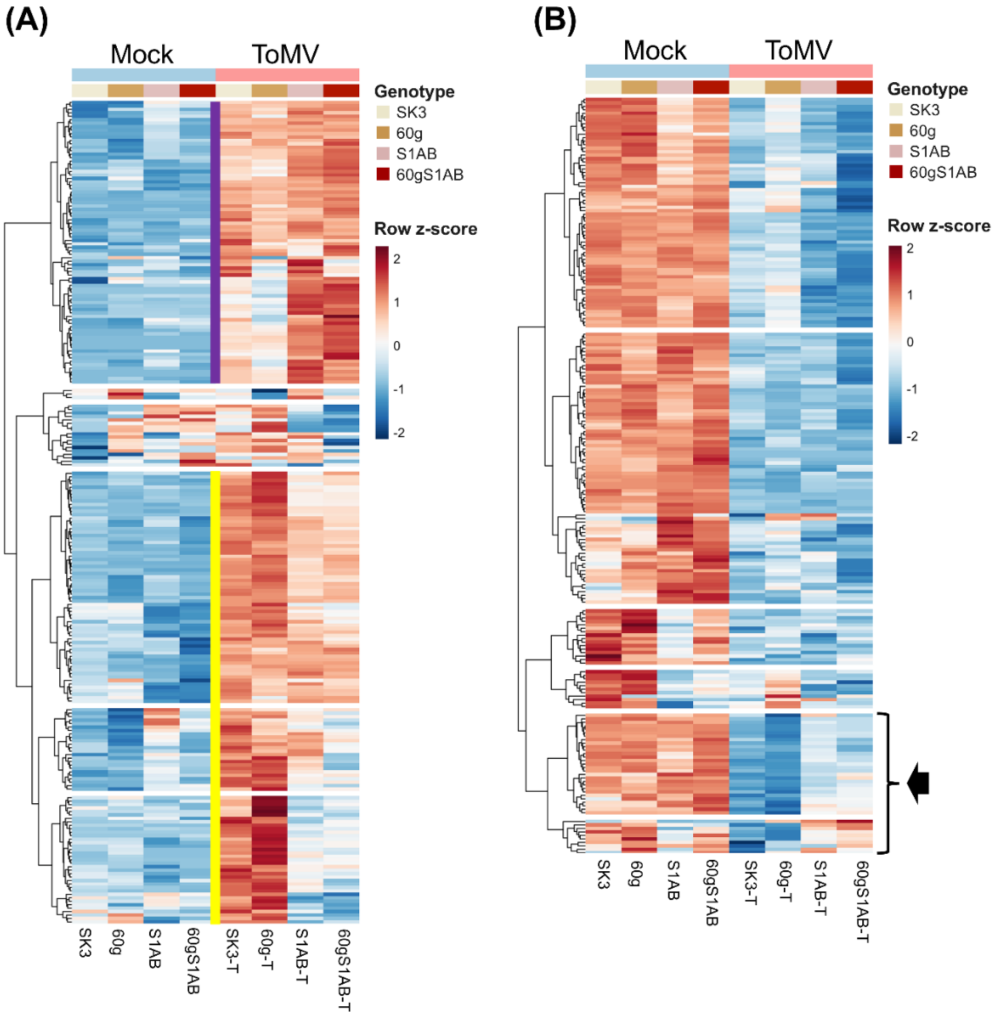

**Fig S9. Heatmaps of differentially expressed genes assigned to response to hormone (A, B) and signal transduction (C) in the comparison of KD lines with SK3.** Those expressed less **(A, C)** or more **(B**) than SK3 in either KD line were further filtered for the upregulation in ToMV-inoculated samples. The genes selected for heatmaps in Fig. 5F and Fig. 6F were highlighted with yellow and purple lines.

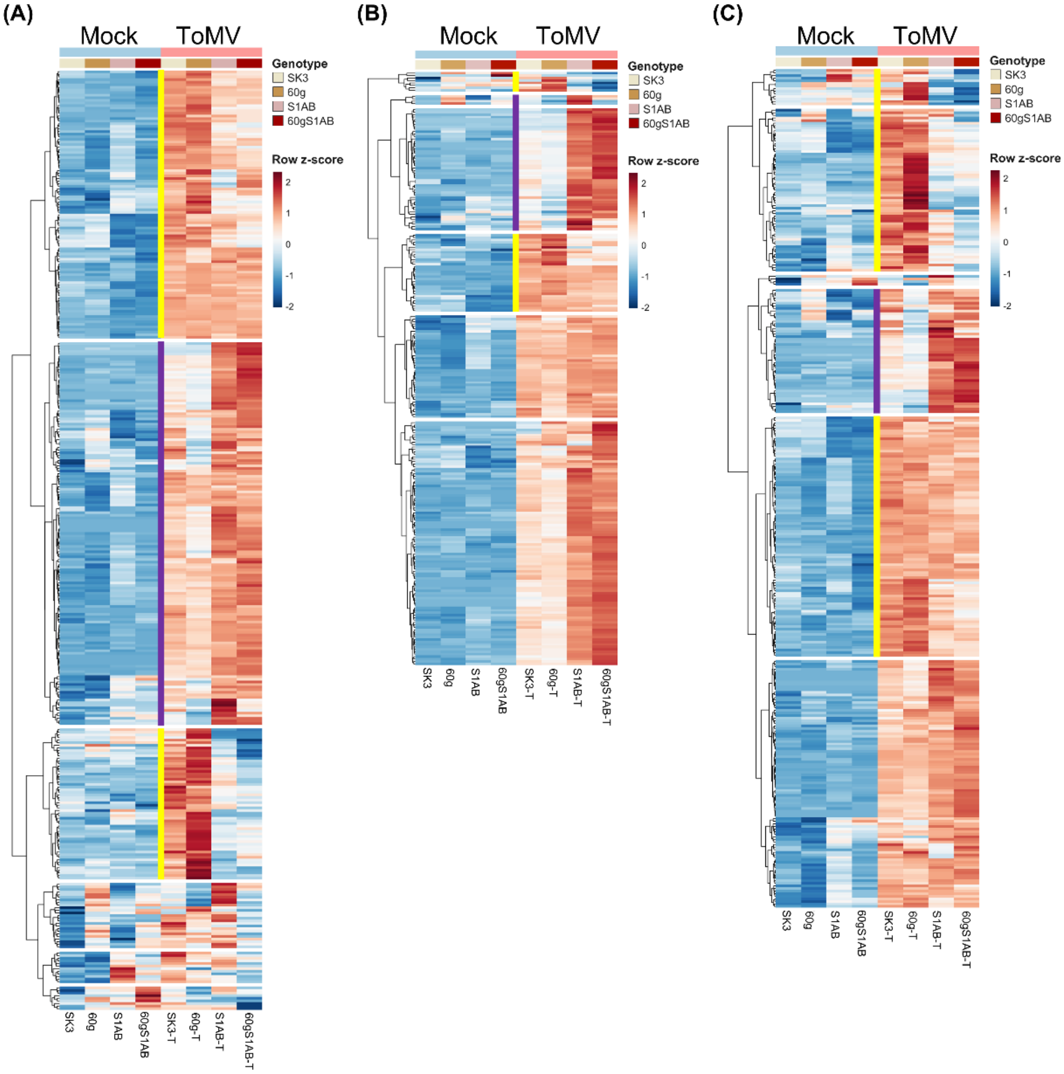

**Fig S10. Dot plots for expression of SdVR candidates examined.**

Normalized count data for selected NLR class resistance genes **(**R-like genes**; A)**, UDP-glycosyltransferase genes **(B)**, Gibberellic Acid Stimulated Transcript gene (GAST; **C**), and Myosin **(D**) genes were plotted.

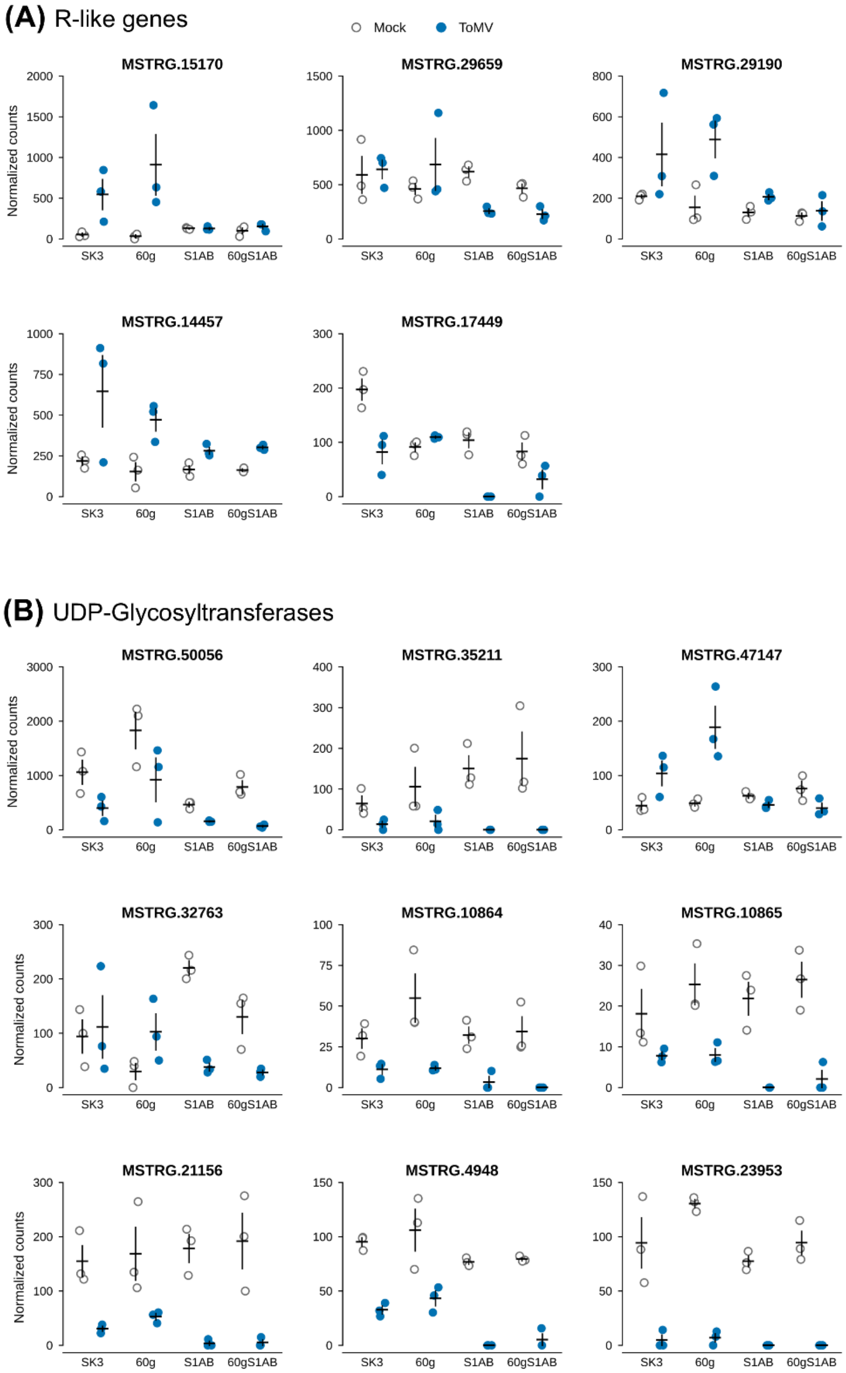


**Continues to the next page**

**(C)** GAST

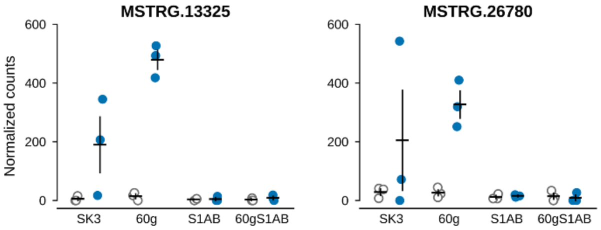


**(D)** Myosin

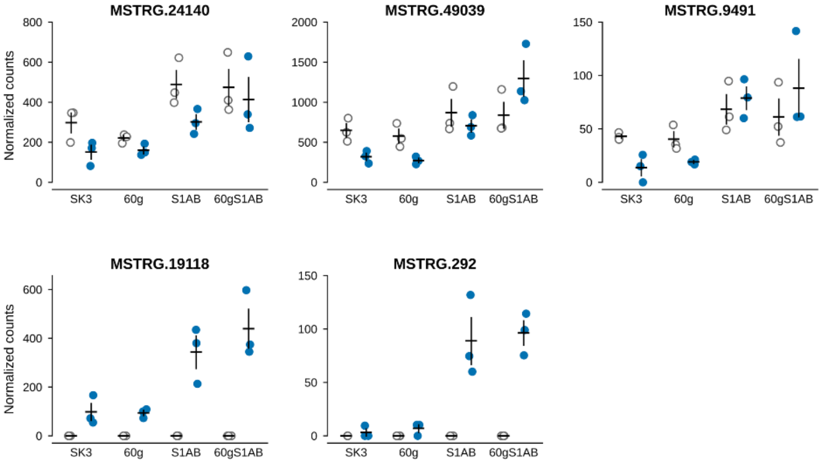

**Fig S11. Knockdown of *NtCBP60g* alleviates infection-associated growth suppression.**

**(A)** Representative images of plants at 55 dpi following ToMV inoculation on three leaves (1 µg $mL^{-1}$). **(B)** RT-qPCR analysis of *NtFT5* expression in SK3 and the KD lines at 0 and 3 dpi with ToMV (10 µg $mL^{-1}$). Relative expression levels were normalized to those of SK3 at 0 dpi. Percentages above the brackets indicate the reduction in *NtFT5* expression at 3 dpi relative to 0 dpi for each genotype. Asterisks indicate statistically significant differences between 0 and 3 dpi within each genotype (*, $P < 0.05$; ****, $P < 0.0001$). Comparisons between genotypes at 3 dpi were performed relative to SK3 (ns, not significant). Statistical significance was determined by two-way ANOVA followed by a multiple-comparison test.

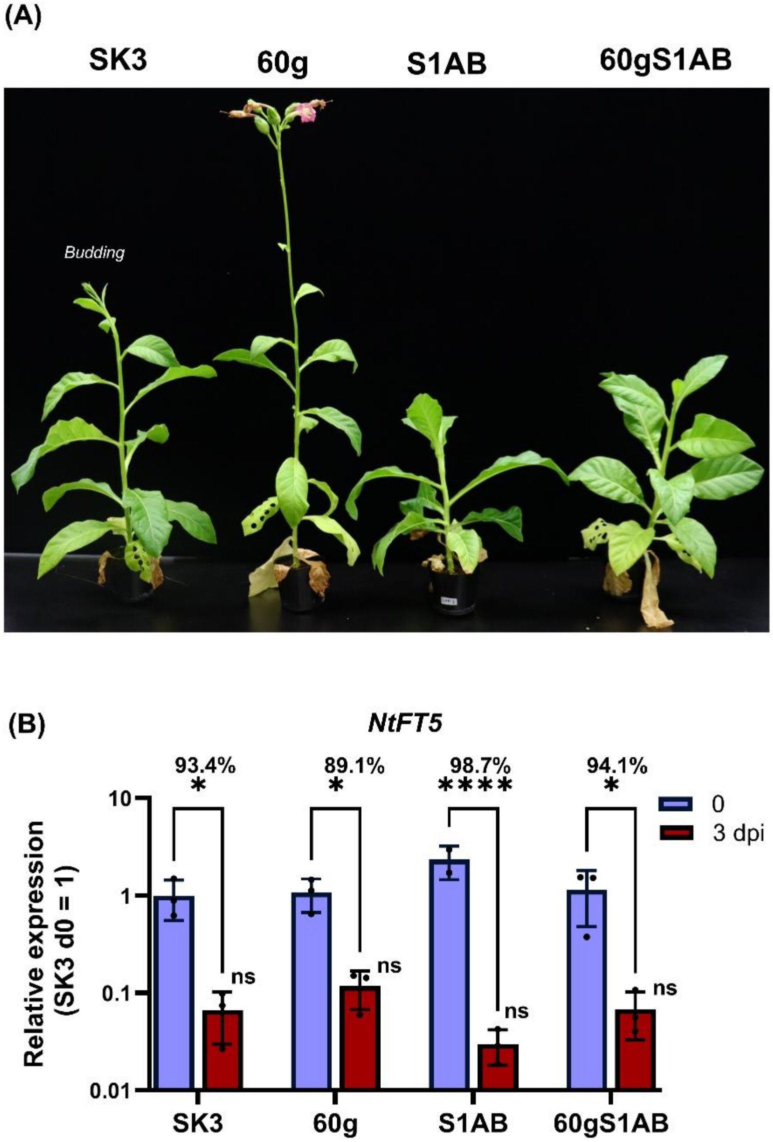

**Fig S12. Heatmaps of selected photosynthetic (A) and oxidative stress response (B) genes**. Those expressed less **(A)** or more **(B)** than SK3 in either KD line were further filtered by the response to ToMV infection: down- (A) or up-regulated (B).

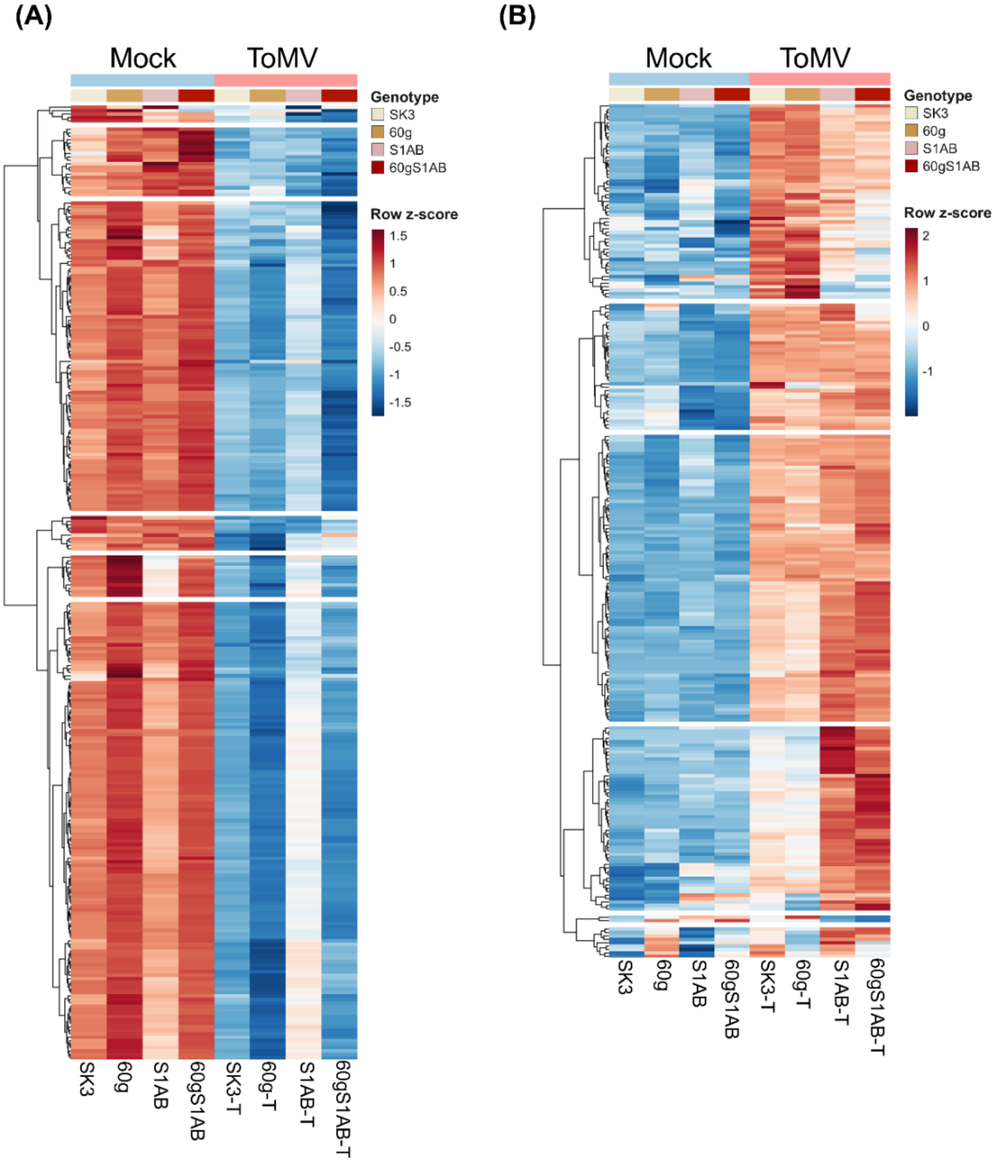

**Fig S13. Heatmap of SA biosynthetic gene candidates in mock- and ToMV-inoculated SK3 and KD lines.** The candidate genes were identified by BLAST searches against the assembled transcript sequences using the following amino acid sequences from the Edwards et al. (2017) database available through the Sol Genomics Network as queries: Nitab4.5_0000101g0270.1, Nitab4.5_0000582g0180.1, Nitab4.5_0000754g0260.1, Nitab4.5_0002130g0010.1, Nitab4.5_0005320g0020.1, Nitab4.5_0008883g0010.1, and Nitab4.5_0012382g0010.1 for PAL; Nitab4.5_0000483g0220.1 for CNL; Nitab4.5_0000097g0050.1 for CHD; Nitab4.5_0001056g0040.1 for KAT1; Nitab4.5_0000130g0220.1 and Nitab4.5_0003002g0030.1 for BEBT (HSR201); and Nitab4.5_0001236g0010.1 and Nitab4.5_0010392g0010.1 for BSE (HSR203J).

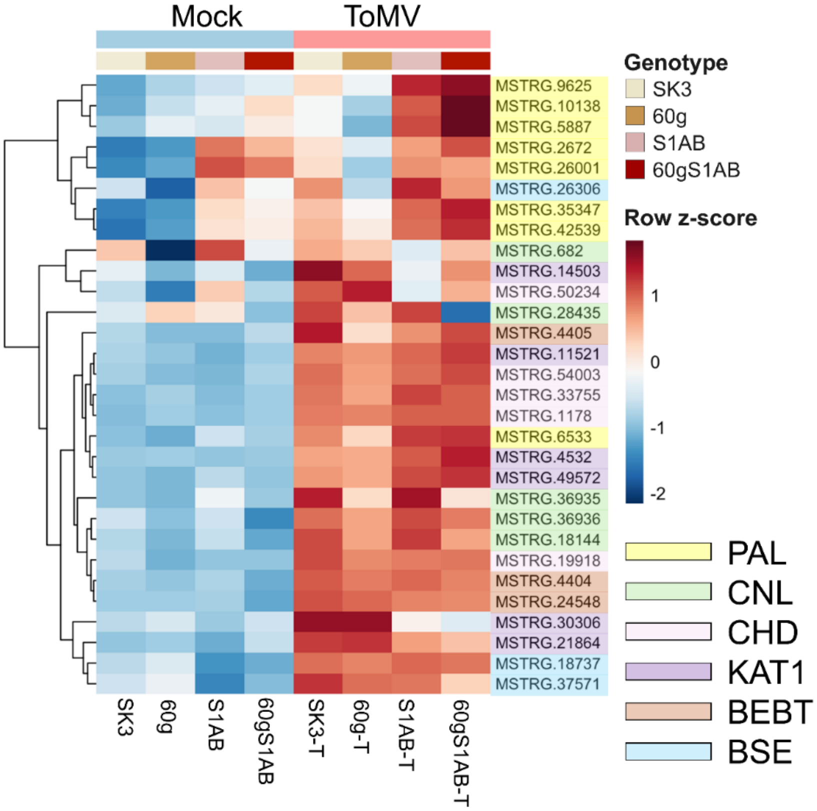

**Table S1. Accession numbers of genes analyzed in this study**

| | **Accession numbers** | | |
| --- | --- | --- | --- |
| **Gene** | **Edwards et al. (2017)** | **TN90 (Sierro et al., 2014)** | **Referred to in this study** |
| *NtSARD1* | Nitab4.5_0008832g0010.1 | mRNA _143617 gene_67214 | *NtSARD1AS* |
| | Nitab4.5_0006493g0020.1 | mRNA _9237 gene_4340 | *NtSARD1AT* |
| | Nitab4.5_0000208g0370.1 | mRNA _182703 gene_85183 | *NtSARD1BS* |
| | | mRNA _167933 gene_78263 | *NtSARD1BT* |
| *NtCBP60g* | Nitab4.5_0011716g0010.1 | mRNA _48366 gene_22631 | *NtCBP60gS* |
| | Nitab4.5_0000368g0370.1 | mRNA _150836 gene_70565 | *NtCBP60gT* |
| *NtHSR201* | Nitab4.5_0000130g0220.1 | NS | NA |
| | Nitab4.5_0003002g0030.1 | NS | NA |
| *NtHSR203J* | Nitab4.5_0001236g0010.1 | NS | NA |
| | Nitab4.5_0010392g0010.1 | NS | NA |
| *NtPALA* | Nitab4.5_0000754g0260.1 | NS | NA |
| | Nitab4.5_0002130g0010.1 | NS | NA |
| *NtPALB* | Nitab4.5_0005320g0020.1 | NS | NA |
| | Nitab4.5_0000101g0270.1 | NS | NA |
| *NtPR1* | Nitab4.5_0004861g0040.1 | NS | NA |
| *NtFT5* | Nitab4.5_0000751g0180.1 | NS | NA |
| | Nitab4.5_0000819g0010.1 | NS | NA |
| *NtWRKY29* | Nitab4.5_0003015g0080.1 | NS | NA |
| | Nitab4.5_0007163g0030.1 | NS | NA |

NS: Not searched

NA: Not applicable

**Table S2. Primers used for plasmid construction**

| Target and primer names | Sequence |
| --- | --- |
| ***NtCBP60g* knockdown** | |
| GG-CBP60gT-PcUBI | TATGTTATGTATGTGCAGCTCTAGATGAACTCTTCCTCAGTCC |
| GG-CBP60gT-F | TTGGTCTCTCTACCCTTTTCACCGGTAGTA |
| GG-CBP60gS-F | TTGGTCTCACTTTTTACAGGGTTAAGGAGT |
| GG-CBP60g-GUS-F | TTGGTCTCTAAAGGGGCGAACAGTTCCTGATTA |
| GG-CBP60g-GUS-R | AAGGTCTCTAAAGGGCACAGCACATCAAAGAGA |
| GG-CBP60gS-R | AAGGTCTCAGTAGAAGGAAGTGTATCCTCA |
| GG-CBP60gT-HSPter | TCATCTTCATCTTCATAAGAGCTCTGAACTCTTCCTCAGTCC |
| ***NtSARD1A/B* knockdown** | |
| GG-SARD1AS-F | TTGGTCTCAGGGTGAATGGGCCGCCACTG |
| GG-SARD1AS-R | TTGGTCTCAGTAATCAGAAACCACCATTATG |
| GG-SARD1AT-F | TTGGTCTCTATGAGCCAGCACTGCTAACTCA |
| GG-SARD1AT-R | TTGGTCTCGACCCTCAGAAACCACCATTATC |
| GG-SARD1BS-F | TTGGTCTCACAAAGGTGCTTCATCAGAATGC |
| GG-SARD1BT-F | TTGGTCTCATTACTCAAGGAGAACAGAATGC |
| GG-SARD1BT-R | AAGGTCTCATTTGAAGTAATGTAATTCCCCT |
| GG-SARD1-GUS-F | TTGGTCTCTTCATGGGCGAACAGTTCCTGATTA |
| GG-SARD1-GUS-R | TTGGTCTCGTCATGGCACAGCACATCAAAGAGAT |
| HiFi-KD_SARD1BS-HSPter-R | TCATCTTCATCTTCATAAGAGCTCTCACAAGTAATGTAATTCTC |
| HiFi-KD_SARD1BS-PcUbi_pro-R | TATGTTATGTATGTGCAGCTCTAGATCACAAGTAATGTAATTCTC |
| ***NtSARD1*A/B and *NtCBP60g* overexpression** | |
| ER8p_L_H-F | GAAGCTAGTCGACTCTAGCCTCGAGGGTTCTGGTGGAAGTGGAGGTTATCCATATG |
| L_H_ER8pA-R | GCTGGGAGGCCTGGATCGATCAAGCATAATCTGGAACATCATATGGATAACCTCCAC |
| Chip_SARD1AS-F | GAAGCTAGTCGACTCTAGCCACCATGGCTGCTAAACGGTTTTTTG |
| Chip_SARD1AS-R | ACTTCCACCAGAACCCCCGAAACCACCATTATGATCAGCAG |
| Chip_SARD1BS-F | GAAGCTAGTCGACTCTAGCCACCATGGCAGCTAAAAGATACTTTGATG |
| Chip_SARD1BS-R | ACTTCCACCAGAACCCCCCAAGTAATGTAATTCTCCTTCAGAAGAAG |
| Chip_CBP60g_S-F2 | GAAGCTAGTCGACTCTAGCCACCATGAAAAGGAATATCAATCGGGATA |

| | |
|---|---|
| Chip_CBP60gS-R | ACTTCCACCAGAACCCCCGATATCTACATGTAAAAGCCTTTCCAT |
| Chip_CBP60g_T-F | GAAGCTAGTCGACTCTAGCCACCATGGTACAAAAAAGGAATATCAATCG |
| Chip_CBP60g_T-R | ACTTCCACCAGAACCCCCGATATCTACATGCAAAAGCCTTTCCAT |

**Table S3. Primers for expression analysis and virus detection/quantification.**

| **Target** | **Primer sequence** | | **Reference** |
| --- | --- | --- | --- |
| | **Forward** | **Reverse** | |
| *NtSARD1A* | CGACCCAAACCAACCAAATTAC | GCGGAAGAGACGTTGTCTAAG | This study |
| *NtSARD1B* | GCTAACTTCACATGGCATCAAG | ACATCCCGCTTCCAAGTATC | Unung et al., 2024 |
| *NtCBP60g* | TGCGTGAAGAGATTGAGAGAAC | TGAGGGTCAGAGAAGGAGTTAG | This study |
| *NtHSR201* | GACTAGAGGTGGATTTGGAGAAG | ACTAGCCACACCAGGAATTG | This study |
| *NtHSR203J* | ACGCAGATTTCAACCGAGTA | GCGAGTCGTAGTGGAGATAAG | This study |
| *NtPR1* | CTCAACAAGACTATTTGGATGCC | CCTCAGCTAGGTTTTCGCCGTATTG | Unung et al., 2024 |
| *NtPAL* | ACTGACCATTTGACACACAAG | CGCCTTCACATAAGAGCT | This study |
| *NtWRKY29* | GCAGCTCAAAGGGATGTTTAG | TTCTACGAGTTGGCTGACTATG | This study |
| *NtEF1α* | TGAGATGCACCACGAAGCTC | CCAACATTGTCACCAGGAAGTG | Unung et al., 2024 |
| ToMV RNA | CACACGTTAGTTCAGCAAAGG | CGACCAGGGACAAGAATTAGATC | This study |
| *Nia-1* | CGGTAATCGGCCATCTTTTC | CGAGTTTTCGAGCTAATGGA | Korchinski et al., 2016 |
| *oprF* | AACTGAAAAACACCTTGGGC | CCTGGGTTGTTGAAGTGGTA | Ross & Somssich, 2016 |
| *NtFT5* | TGGAGATGACCTTCGTACCT | CACCTGTGGTAGCTGGAATATC | This study |
